# GeneField discovers shared gene expression gradients with spatially varying directions

**DOI:** 10.64898/2026.12.27.777020

**Authors:** Yuxin Hu, Xinyi Li, Tong Jin, Zijie Jin

## Abstract

Gene expression patterns in tissues often change continuously along spatial axes, reflecting biological processes such as metabolic zonation, invasion fronts, and immune interfaces. Existing methods report spatially variable genes, discrete domains, or a single tissue-wide coordinate, but none jointly identifies where a group of genes changes, which genes change together, and in which direction. Here we present GeneField, which reports each shared gradient as a triplet comprising a connected region, a gene group, and a direction field that can vary within the region. In 336 simulated slices, GeneField recovered the region, genes, and direction together for 78% of preset programs, compared with at most 36% for other methods, and 99.5% of its reports were supported by the true field. In head and neck squamous cell carcinomas, local directions followed curved tumor boundaries and pointed into or out of tumor nests as expected in 20 of 21 patients. Toward nest interiors, differentiation markers increased and markers of partial epithelial-mesenchymal transition often decreased. In gastric cancer, gradients extended within annotated compartments. In 14 of 15 patients, local directions predicted expression differences between neighboring spots in tiles withheld from both discovery and confirmation. In hepatocellular carcinomas resected after neoadjuvant immunotherapy, the fields located lymphoid niches and opposing gradients of tumor gene expression. Protein imaging in an independent cohort supported spatial changes in cell composition along MHC class II-matrix gradients. GeneField thus turns spatial transcriptomics data into statements of which genes change together, where, and in which direction, which can be compared across samples and tested experimentally.

## Introduction

Many tissue functions are organized along continuous spatial axes rather than within sharply bounded compartments. For example, hepatocytes change their metabolic programs gradually from the portal to the central vein [1], morphogen gradients position cell fates during development [2], and the laminar organization of the cortex is reflected in graded expression across layers [3]. In tumors, expression changes across the boundaries between malignant cells, stroma, and immune infiltrates, and the position and orientation of these interfaces may influence the infiltration of effector cells into tumor tissue [4]. Sequencing-based spatial transcriptomics now enables transcriptome-wide profiling of gene expression at thousands of locations in a single section [5-7], which in principle allows such axes to be mapped without prior knowledge of the genes involved.

Existing computational approaches capture parts of these spatial patterns. Methods for identifying spatially variable genes (SVG) test each gene for spatial dependence [8-13] and some group significant genes into co-expression patterns [8, 14]. The resulting gene lists [15] do not specify where the genes change together or in which direction. Spatial domain methods partition a section into discrete clusters based on expression similarity [16-20], but continuous variation within a domain and gradients that cross domain boundaries are averaged out. Spatial factorization and dimension reduction methods describe expression with latent factors or embeddings [21-23], but the loadings are not tied to a delimited tissue region. Some methods designed for gradients, such as Belayer, GASTON, and GASTON-Mix, estimate a tissue-wide coordinate such as an isodepth or a layer axis along which genes vary [24-26], and others, such as LSGI and SLOPER, summarize local gradients of expression programs [27, 28]. These methods assume one dominant axis for the section, or analyze genes or factors separately, and none of them reports which genes share a direction of change, where this holds, and how the direction varies across the region.

Three challenges remain in identifying shared gene expression gradients in spatial transcriptomics data: (1) The genes involved and the region where they change must be inferred jointly. For instance, genes that increase together across a tumor-stroma interface may vary independently elsewhere, making their association difficult to detect across the whole section. (2) The direction of increasing expression can vary within a region even when the genes remain locally aligned. For example, when expression increases toward the center of a lymphoid aggregate, gradients on opposite sides point in opposite directions and can be canceled when averaged. (3) A further challenge is to apply an appropriate statistical test for the gene fields. A test based on the group average alone can yield a significant result even when only a few genes drive the gradient. An appropriate testing procedure must therefore assess both the magnitude of the group gradient along the inferred directions and the extent to which individual genes follow those directions.

Here we present GeneField, a method that discovers spatial gene fields in spatial transcriptomic datasets. GeneField estimates a local expression gradient for every gene at every location and looks for genes whose gradients agree in some regions. GeneField reports each gene field as a triplet (R, G, V) of a connected region R, a gene group G, and a direction field V that assigns a unit vector to every location in R representing local gene expression patterns. In a simulation benchmark with known ground truth, GeneField recovered most gene expression programs with high precision and outperformed four gradient-based methods. Applied to head and neck squamous cell carcinomas, its direction fields agreed with the tumor-stroma architecture in 20 of 21 patients, located lymphoid and macrophage gradients in the stroma, and ordered cancer-cell states within tumor nests. In 33 gastric cancer sections with annotations available for every spot, the identified fields predicted expression at withheld spots and followed the annotated compartments. In hepatocellular carcinomas resected after neoadjuvant immunotherapy, GeneField delineated immune-stromal interfaces, lymphoid niches, and tumor-state gradients that matched the tissue structure. Compared on the same tumors with three existing methods, only GeneField stated in one output which genes change, where, and in which direction.

## Results

### GeneField discovers region-gene-direction triplets in spatial transcriptomics data

GeneField takes as input a spatial transcriptomic dataset with raw count matrix and spot coordinates, and returns spatial gene fields (Fig. 1a). Each field is a triplet (R, G, V), containing a connected region R of locations, a group G of genes, and a direction field V that assigns a unit vector to every location in R pointing in the direction in which the group’s expression increases. Because V can vary across the region, the same representation can describe linear trends, radial patterns around a source, or curved gradients.

**Figure 1:**
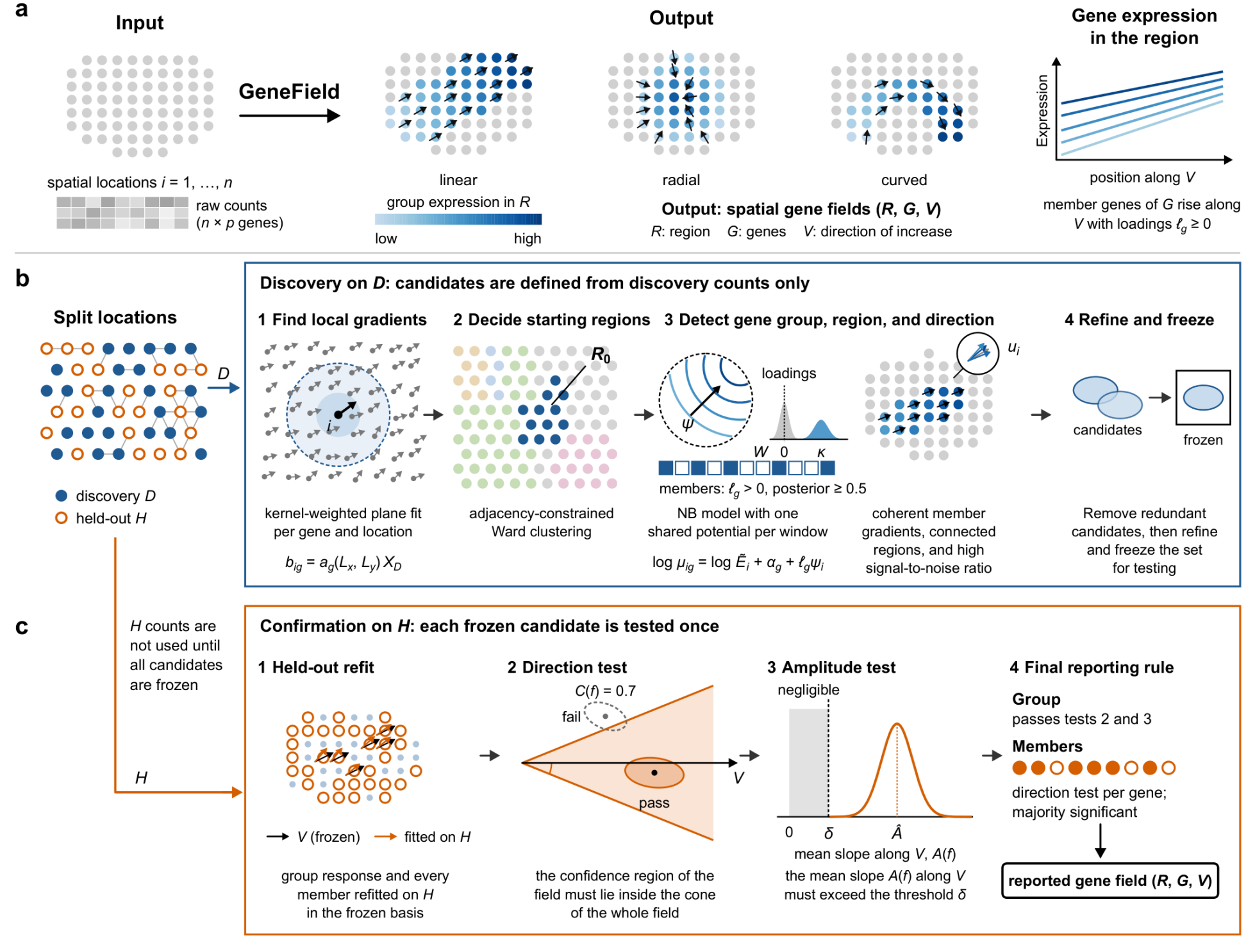
Overview of GeneField. **a**, Input and output. GeneField takes raw counts and spot coordinates and reports spatial gene fields, each a triplet (*R, G, V*) of a connected region *R*, a gene group *G*, and a direction field *V* that assigns a unit vector to every location in *R*. Linear, radial, and curved fields are illustrated. **b**, Discovery. Locations are split into a discovery set *D* and a held-out set *H*, and candidates are defined from the counts in *D* only: local gradients are estimated for every gene, the section is partitioned into starting regions, a gene group, its region, and its direction field are detected around each starting region. Redundant candidates are removed, the top-ranked candidates are refined, and the resulting set is frozen for testing. **c**, Confirmation. Each frozen candidate is tested once on *H*. A gene field is reported when its group field is aligned with *V* (direction test), its mean slope along *V* exceeds a minimum amplitude *δ* (amplitude test), and a majority of its member genes pass the direction test.

To avoid testing a pattern on the data used to find it, GeneField first splits the locations into a discovery set for pattern detection and a held-out set for pattern confirmation (Fig. 1b). Each location is paired with its nearest unassigned neighbor and the two members of the pair are allocated to different sets, so that both sets cover the whole section at about half the density. Every step that defines a candidate uses counts in discovery set only, and counts in held-out set are used for confirmation and testing. GeneField discovery proceeds in three steps. First, GeneField estimates a local gradient for every gene and location from discovery counts by kernel-weighted local planes, and partitions the section into small domains by spatially constrained clustering, which serve as starting regions. Second, within each starting region it fits a negative binomial shared-field model in which every member gene follows a common smooth potential with its own non-negative loading, so that all members increase in the same direction. Starting potentials are taken from the leading patterns of gene-wise quadratic fits, and members are selected by a two-component mixture model of the fitted loadings together with a check that the gene’s own field is aligned with the potential. Third, the discovery gradients of the members are converted into a noise-weighted coherence score at every location. A connected region of discovery and held-out locations is grown where many members point in a consistent direction with a joint signal-to-noise ratio of at least 2, and the normalized mean member gradient defines V.

The confirmation step then tests each frozen triplet on the held-out locations (Fig. 1c). The group response and each member gene are refitted on held-out counts with robust covariance [29]. A triplet is reported only if three conditions hold: the group field points along V, its mean slope along V exceeds a minimum amplitude, and a majority of member genes are individually aligned with V. The direction and amplitude conditions are combined into a single group test [30], and the false discovery rate of the group tests is controlled across all frozen candidates [31]. Each reported triplet is thus defined on discovery locations and supported by independent held-out counts, and the amplitude threshold excludes gradients that are statistically detectable but negligible in size.

### GeneField recovers gene fields with high precision and recall in simulations

We compared GeneField with four methods on 336 simulated Visium slices based on the spot layout and sequencing depths of a human dorsolateral prefrontal cortex sample [3] (Methods). Each slice comprised three blocks with a total of 2,400 spots and 800 genes. We planted 729 programs across 243 positive slices, with one linear, one radial, and one curved gradient per slice. We varied mean expression, group size, gradient strength, and count overdispersion in a factorial design. The remaining slices had constant biological expression rates. These included 81 matched null slices and 12 difficult nulls with spatially correlated capture effects, exposure error, and ambient RNA. To evaluate all methods on the same criteria, we converted the outputs of LSGI [27], SLOPER [28], GASTON [25], and GASTON-Mix [26] to regions, gene groups, and direction fields using fixed rules. Joint recovery required a single report to match the region, member genes, and local directions of a planted program.

GeneField jointly recovered the region, genes, and direction for 78.1% of planted programs, compared with 36.4% for LSGI and 2.3-4.3% for the other methods (Fig. 2a). SLOPER recovered gene groups almost as often as GeneField (76.0% versus 78.3%). Regional recall, however, was 80.1% for GeneField and 9.2% for SLOPER. Several triplets could describe the same planted program, but each program contributed at most one match to joint recall (Methods). We then assessed precision separately by asking whether the simulated biological expression gradients supported each report. Across the 205 positive slices on which GeneField reported triplets, the mean proportion supported by the true field was 99.5%. The corresponding mean was 11.1% for LSGI and below 2% for the other methods (Fig. 2a). We also compared direction errors only among jointly recovered programs (Fig. 2b). The mean angular error was 8.2° for GeneField, 6.3° for LSGI, and 5.7° for SLOPER.

**Figure 2:**
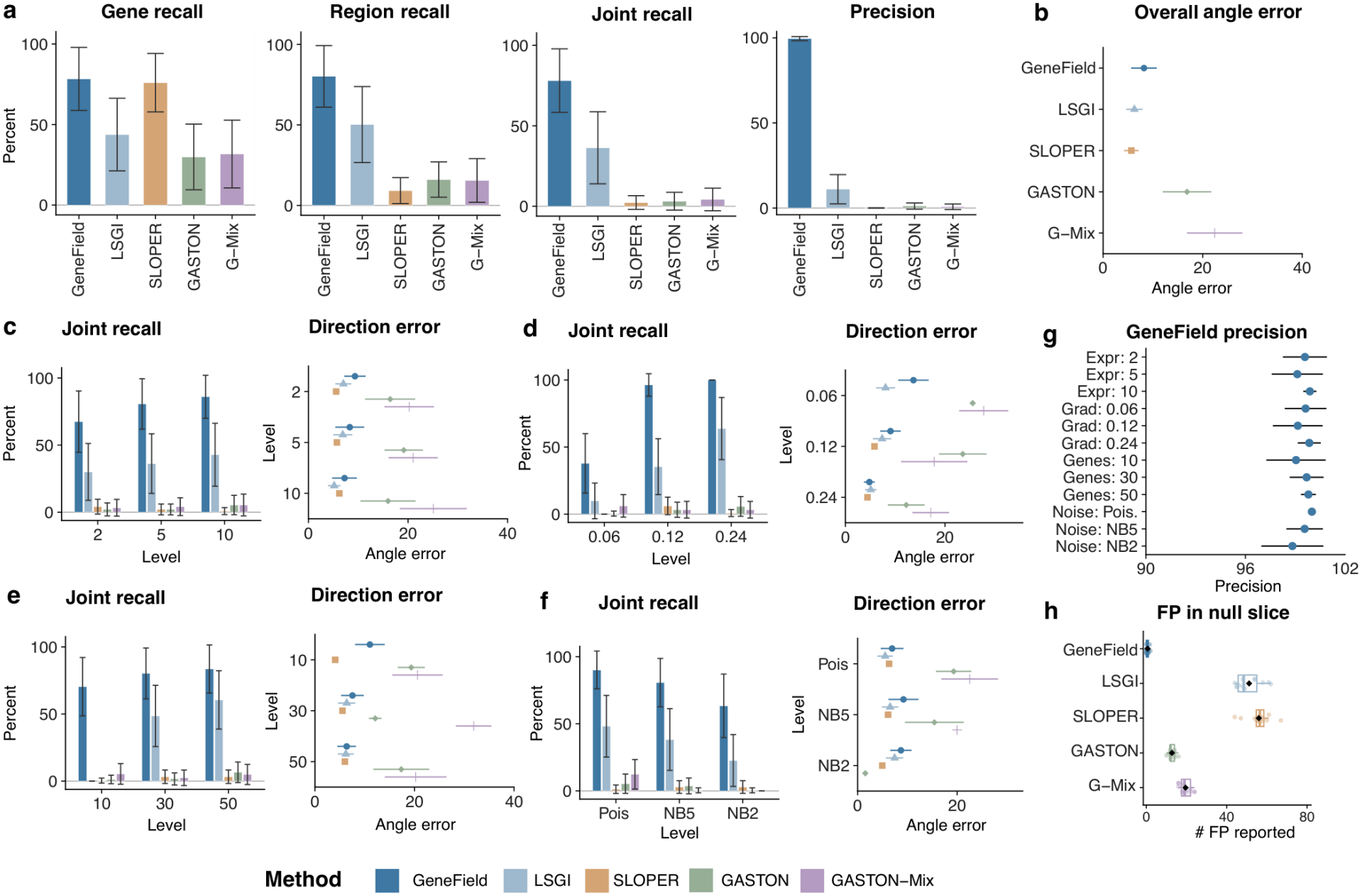
Benchmark of GeneField and four gradient-based methods on simulated slices. **a**, Gene-set recall, region recall, and joint recall (region, genes, and direction recovered together) of the planted programs, and precision of the reports against the true field, on the positive slices (n = 243). Each GeneField report corresponds to one confirmed triplet before merging. **b**, Direction error of jointly matched reports (n = 198, 105, 17, 20, and 23 slices with at least one joint match for GeneField, LSGI, SLOPER, GASTON, and GASTON-Mix). **c**-**f**, Joint recall (left) and direction error (right) by mean expression of the member genes (**c**), gradient strength (**d**), group size (**e**), and count noise (**f**); n = 81 slices per level. **g**, Precision of GeneField at each level of each factor. In a-g, bars and points are means over slices, and error bars are ±0.5 s.d. **h**, Number of false-positive reports per difficult null slice (n = 12 slices); boxes, median and interquartile range; whiskers, 1.5× the interquartile range; diamonds, means. G-Mix, GASTON-Mix; FP, false-positive reports.

Gradient strength had the largest effect on joint recovery (Fig. 2c-f and Supplementary Fig. 1). Recall rose from 37.9% at the weakest gradient (0.06 log rate per 100 µm) to 100% at the strongest (0.24 log rate per 100 µm). Over the same range, the mean direction error fell from 13.7° to 4.8° (Fig. 2d). Recall increased with expression level and group size and declined with overdispersion (Fig. 2c,e,f). GeneField recovered 70.4% of 10-gene programs, whereas LSGI recovered none. Linear, radial, and curved programs had similar joint recall (77.4-78.6%). We traced most failures to the discovery stage. Among 160 missed programs, 150 lacked a compatible candidate before confirmation. Too few member genes had been recruited in 146 cases. Only ten had a compatible candidate that failed the held-out tests.

Precision for GeneField remained at or above 98.8% at every level of every factor (Fig. 2g). GeneField made no report in any of the 81 matched null slices. The other methods averaged 0.4-30.4 reports per slice under these conditions. Across the 12 difficult null slices, GeneField made eight reports, with half the slices yielding none. This amounted to 0.67 reports per slice, compared with 12.8-56.0 reports per slice for the other methods (Fig. 2h). Seven GeneField reports followed gradients created by technical effects in the measured proportions. These counted as false positives because the underlying biological expression rates were constant.

### GeneField resolves tumor-stroma interfaces and spatial gradients in cancer-cell state markers in head and neck squamous cell carcinoma

We first applied GeneField to a published 10x Visium dataset of head and neck squamous cell carcinomas (HNSCC) from 24 patients [32]. The dataset comprised one section per patient and 77,604 spots across oropharyngeal, oral cavity, and laryngeal tumors. In these tumors, malignant cells grow in nests surrounded by stroma. Basal-like cells line the nest periphery, and keratinizing differentiation increases toward the nest center [32, 33]. We analyzed each section independently using raw counts and spot coordinates without tissue annotations. GeneField reported 90 triplets across 22 sections, with a median of 288 spots and 80 genes each (Supplementary Fig. 2a). For the tumor analyses, we grouped reported triplets within each section by similarity in region, gene membership, and local directions (Methods). Each group of one or more triplets defined a gene field, yielding 71 fields in HNSCC (Fig. 3a and Supplementary Fig. 2b).

**Figure 3:**
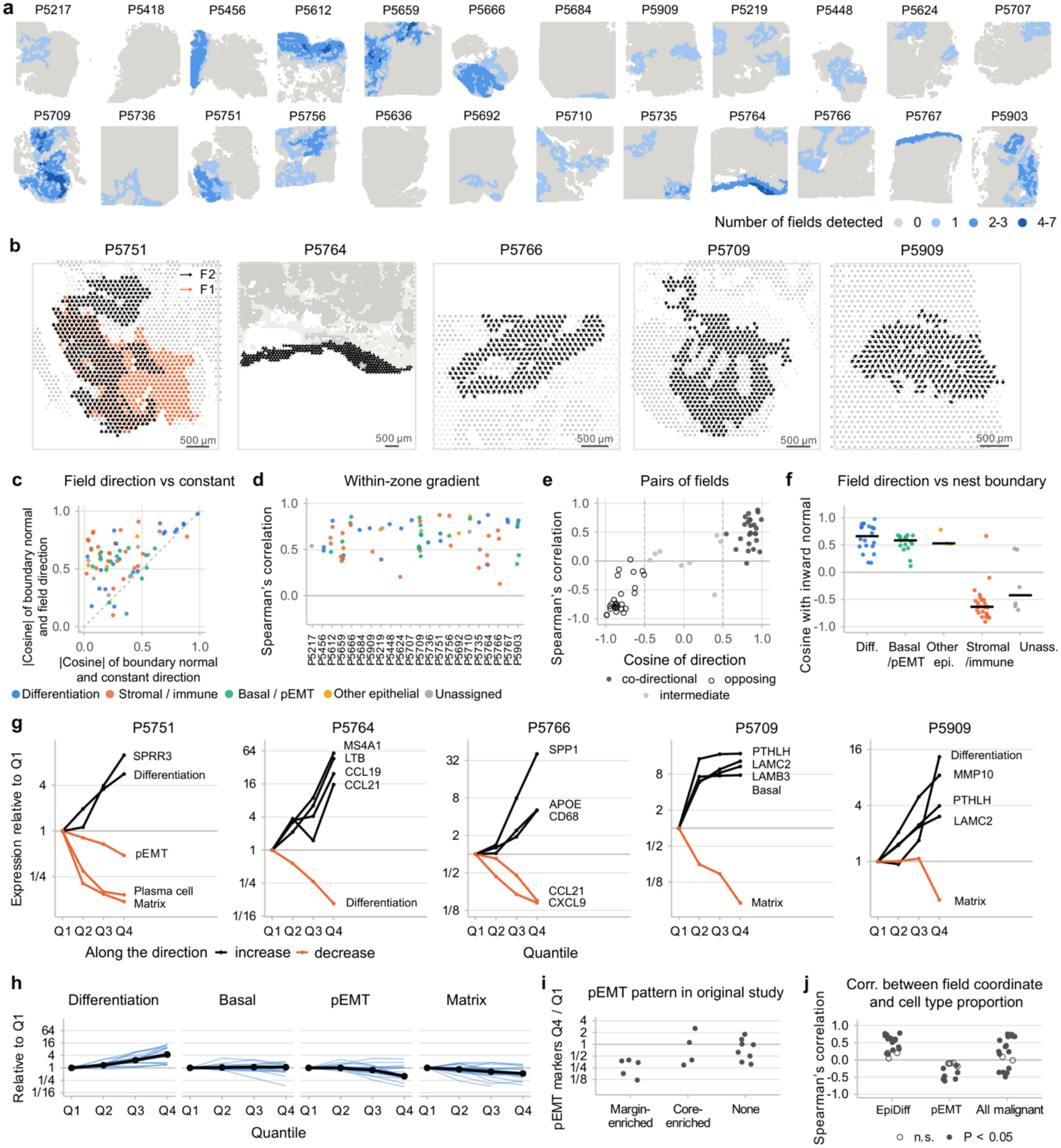
GeneField analysis of 24 head and neck squamous cell carcinomas. **a**, Number of gene fields covering each spot after merging similar reported triplets within each section. **b**, Example fields; arrows, direction at each spot; dark and light gray dots, epithelial and non-epithelial spots. **c**, Absolute cosine with the normal of the epithelial boundary for the direction field against that for a constant direction equal to its mean. **d**, Spearman correlation between the field coordinate and the UMI share of the genes of each field, in the zone with the most held-out spots (n = 70 fields). The field coordinate orders spots along the gradient reconstructed from local direction vectors. **e**, Pairs sharing at least 30 spots (62 pairs, including 28 co-directional and 26 opposing pairs, with mean cosines >0.5 and <−0.5, respectively). For the 60 pairs with genes unique to the second field, the mean cosine is plotted against the Spearman correlation between the scalar coordinate of the first field and the UMI share of those genes on shared held-out spots. **f**, Mean cosine between the direction field and the normal of the epithelial boundary pointing into the nest, by the program of each field (n = 71 fields); bars, medians. **g**, Expression of marker genes and marker sets along the fields in **b**, by quartile of the field coordinate, relative to the first quartile. **h**, Marker sets along 18 differentiation fields, as in **g**; thin lines, fields; thick line, median. **i**, Fold change of pEMT markers between the fourth and the first quartile along differentiation fields, by the pEMT pattern of the section in the original study. **j**, Spearman correlation between the field coordinate and the RCTD weights of differentiated (EpiDiff) cancer cells, pEMT cancer cells, and all malignant cells along differentiation fields (n = 18, 12, and 18 fields).

In patient P5751, two gene fields overlapped along the tumor-stroma interface (Fig. 3b). A squamous differentiation program including *KLK5* and *CRCT1* increased toward the nest interior, whereas a fibroblast program including *CXCL12* and *COL5A1* increased toward the stroma. This arrangement matches the known architecture of these tumors, with keratinizing differentiation toward the nest center and fibroblasts in the surrounding stroma. The two fields shared 285 spots, where their local directions were nearly opposite (mean cosine −0.87). As the interface curved, the directions of both programs changed with it. The vectors continued to point into the nest for the differentiation program and out of the nest for the fibroblast program.

We next asked how closely the local directions followed the geometry of tumor nests. The original study divided the epithelium into three zones by distance from the stroma, from the nest edge to the interior [32]. We used these annotations to define the inward normal to the epithelial boundary at each spot. We compared the alignment of the inferred vectors with this normal before and after replacing the vectors in each field with their mean direction. The median absolute cosine with this normal was 0.61 for the local vectors and 0.27 for a single mean direction per field (Fig. 3c and Supplementary Fig. 3a). Every field had at least 10% of its spots in at least two of three compartments, namely non-epithelial tissue, the nest edge (zone 1), and the nest interior (zones 2 and 3; Supplementary Fig. 2c). To examine expression along each gradient, we reconstructed a scalar field coordinate from the local direction vectors by least squares (Methods). The coordinate increases along the inferred gradient. Within this zone, gene-group expression increased with the field coordinate in all fields (Fig. 3d). We also examined pairs of overlapping fields. At shared spots, genes unique to one field generally increased along the coordinate of a co-directional partner and decreased along that of an opposing partner (Fig. 3e and Supplementary Fig. 2d). Most opposing pairs linked epithelial and stromal or immune programs at the nest boundary.

To determine which programs increased on each side of the interface, we matched triplet gene groups to the 16 spot programs of the original study. We assigned each field the most frequent match among its triplets (Methods). The major programs involved squamous differentiation, basal epithelial states, partial epithelial-mesenchymal transition (pEMT), fibroblasts, and immune cells (Fig. 3f). Across 65 annotated fields, epithelial programs increased toward tumor nests and stromal or immune programs toward the stroma, with one exception. All annotated fields had the expected orientation in 20 of 21 patients with assigned fields (Fig. 3f and Supplementary Figs. 2e and 3b). The exception was a macrophage field in P5766 that pointed from the stroma toward the nests. Between the lowest and highest quartiles of the field coordinate, *SPP1* expression rose 41-fold as *CXCL9* expression fell to 17% of its starting level (Fig. 3b,g). The relative expression of *SPP1* and *CXCL9* distinguishes macrophage programs with opposite prognostic associations in HNSCC [34]. The macrophage markers *CD68* and *APOE* increased five-fold along the same field, which placed the *SPP1*-high, *CXCL9*-low state linked to worse prognosis toward the tumor epithelium. In contrast, a lymphoid field in P5764 pointed away from the nests. Expression of the lymphoid chemokines *CCL19* and *CCL21* increased 24- and 16-fold along this field as squamous differentiation markers fell to 11% (Fig. 3b,g). The B-cell marker *MS4A1* and the lymphotoxin gene *LTB* increased 58- and 46-fold along the same field, which pointed toward B-cell-rich lymphoid tissue away from the tumor nests.

Within tumor nests, we examined how markers of cancer-cell states varied with the coordinate of each differentiation field. From the lowest to the highest coordinate quartile, differentiation markers increased in all samples (median 4.4-fold). Basal keratinocyte markers showed no consistent change, and pEMT markers decreased in 12 of 17 evaluable fields (median 0.39-fold, Fig. 3h,i). We used single-cell references from the same or matched patients for deconvolution. The estimated fraction of differentiated cancer cells increased with the coordinate in all 18 fields. The estimated fraction of pEMT cancer cells decreased along all 12 fields in which this state was modeled. This decrease was significant in seven fields (Fig. 3j). Most differentiation fields therefore ordered cancer cells from a pEMT-high state near the nest edge to a differentiated state in the interior. In P5709, a separate field included five genes of the pEMT program (*LAMB3, LAMA3, LAMC2, FGFBP1*, and *F3*), three of which encode the chains of laminin-332, and extended from the stroma into the nest interior. Along its coordinate, *LAMC2* and *LAMB3* increased 13- and 11-fold, respectively, whereas matrix markers decreased to 6% (Fig. 3b,g). Earlier single-cell analyses of HNSCC placed pEMT cells at the invasive front [35]. In P5709, however, the original study reported enrichment of pEMT in the nest cores, consistent with the inward increase in these markers.

Together, these results showed that GeneField recovers gradients along a known tissue axis without annotations, with local directions that follow curved tumor-stroma interfaces. Overlapping fields further separated programs that increased toward opposite sides of the same interface.

### GeneField predicts local expression differences in withheld tiles and traces gradients within gastric tissue compartments

To evaluate the fields with cell types and annotated compartments, we applied GeneField to a published 10x Visium dataset of gastric cancer [36], with 33 primary sections from 19 patients (61,035 spots) and single-cell data from the same cohort. The original study assigned every spot to one of four spatial regions by clustering deconvolved cell-type composition, in agreement with the histological patterns identified by pathologists. The two cancer regions are the negative-immunogenic cancer region (NCR), dominated by *CEACAM*-expressing cancer cells, and the immunogenic cancer region (ICR), occupied mainly by mucous cells. The others are the smooth muscle and stromal region (SMSR) and the lymphocyte aggregated region (LAR).

GeneField reported 245 triplets in 29 of the 33 sections, with a median of 256 spots, and merging similar triplets yielded 182 gene fields (Fig. 4a and Supplementary Fig. 4a). Using the single-cell reference of the cohort, we assigned each field a source cell type, the cell type in which its genes were most specific (Methods). This gave 70 epithelial, 68 stromal, and 44 immune fields, with each class detected in at least 12 patients. The estimated fraction of the source cell type increased with the field coordinate in 92% of fields (Supplementary Fig. 4b). Because deconvolution also uses the genes of the field, we examined marker genes of the source cell type outside the gene group. Their expression increased along 152 fields (Fig. 4b). We also compared local direction vectors with gradients of the estimated source cell fraction computed from held-out spots alone. The median cosine fell from 0.60 to 0.16 when we replaced the local vectors with one mean direction per field (Fig. 4c).

**Figure 4:**
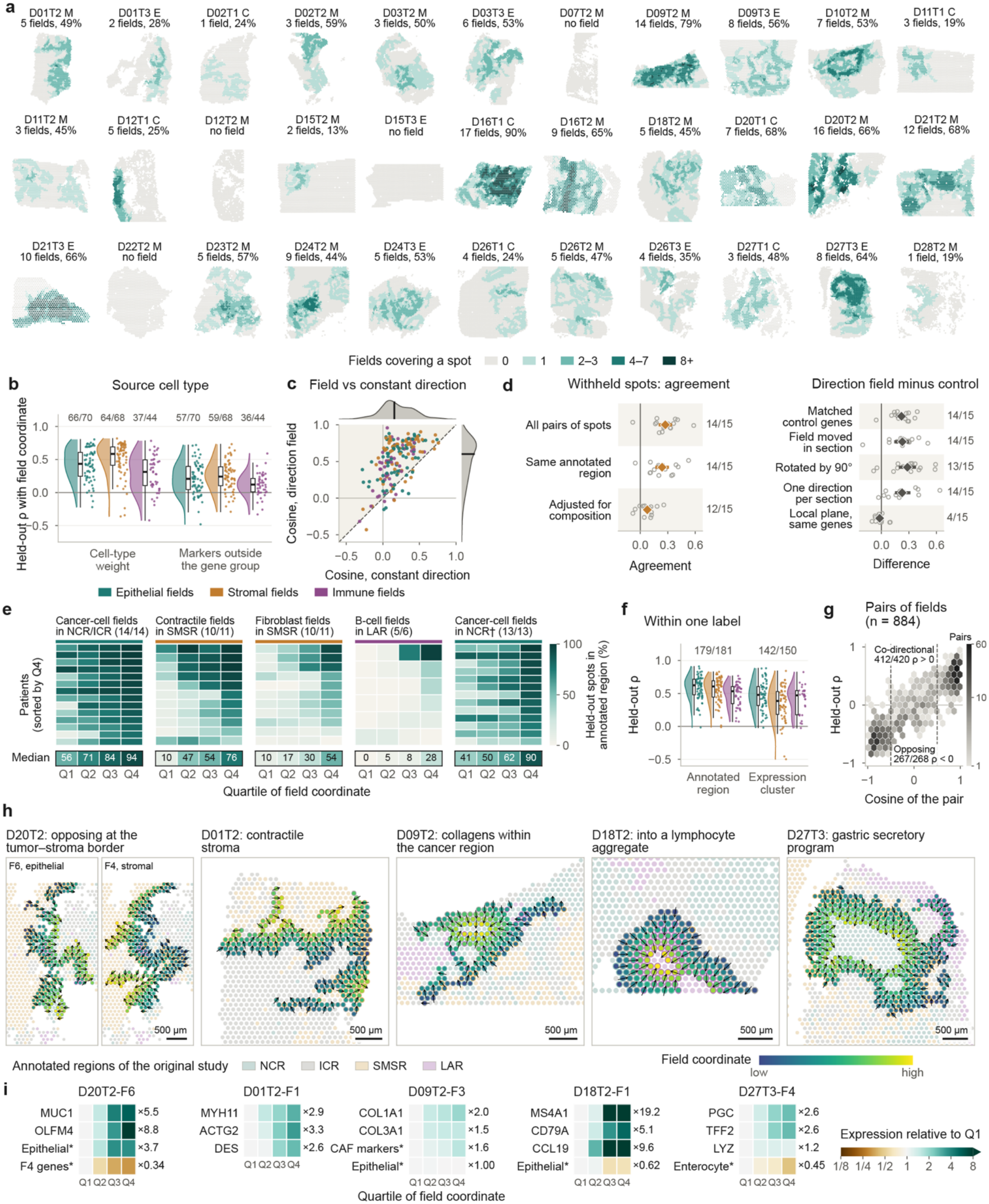
GeneField analysis of 33 gastric cancer sections from 19 patients. **a**, Number of gene fields covering each spot after merging similar triplets. Labels, section, sampling site (C, core; M, in-between; E, edge), number of fields, and percentage of spots covered. **b**, Spearman correlation (ρ), on held-out spots, between the field coordinate and the RCTD weight of the source cell type (left) or the UMI share of its marker genes outside the gene group (right); numbers, fields with ρ > 0 out of all fields. **c**, Mean cosine between the local gradient of the RCTD weight of the source cell type and the direction field (y axis) or its mean direction (x axis); 163 of 182 fields lie above the diagonal. **d**, Prediction in tiles withheld from both discovery and confirmation (n = 15 patients). Left, signed agreement between predicted and observed expression differences for neighboring spots in these tiles. Right, difference from five controls. Bars, 95% bootstrap intervals. Circles, patients; diamonds, means; numbers, patients with a positive value. **e**, Percentage of held-out confirmation spots in the indicated annotated region by quartile of the field coordinate for each reported triplet; rows, patients; †, held-out spots in NCR or ICR only. **f**, ρ between the UMI share of the genes of a field and the field coordinate within its main annotated region (n = 181 fields) or expression cluster (n = 150); numbers, fields with ρ > 0 out of all fields. **g**, Pairs of fields sharing at least 30 spots (n = 884 comparisons): cosine between the two direction fields against ρ between one field’s coordinate and the UMI share of the genes specific to the other. **h**, Example fields; arrows, direction at every third spot; colors of the other spots and of the rim of the field spots, annotated regions of the original study, which GeneField did not use. **i**, Expression of genes and marker sets along the fields in **h**, relative to the first quartile on held-out spots; numbers, fold change in the fourth quartile; *, genes outside the gene group. In **b** and **f**, boxes show the median and interquartile range, and whiskers 1.5× the interquartile range. NCR, negative-immunogenic cancer region; ICR, immunogenic cancer region; SMSR, smooth muscle and stromal region; LAR, lymphocyte aggregated region.

We then asked whether local directions predicted expression differences at new locations. We withheld about a quarter of the spatial tiles from both discovery and confirmation and reran GeneField on the remaining spots. For each reported triplet, we interpolated local directions from nearby training spots. Projecting these directions onto vectors between withheld neighbors predicted the sign and relative size of differences in gene-group expression. We measured signed agreement as the cosine between predicted and observed differences across spot pairs. Signed agreement averaged 0.27 across patients and was positive for 95% of triplets and in 14 of 15 patients (Fig. 4d and Supplementary Fig. 5). Agreement reduced when we replaced the gene group with matched control genes, shifted the region and its direction vectors, or rotated the vectors by 90°. Agreement was higher for GeneField than for a single direction per section in 14 patients. It exceeded that of local planes fitted to the same genes in only four (Fig. 4d). Local planes could also predict expression differences given the gene group, but GeneField additionally identified which genes shared the gradient and where it occurred.

**Figure 5:**
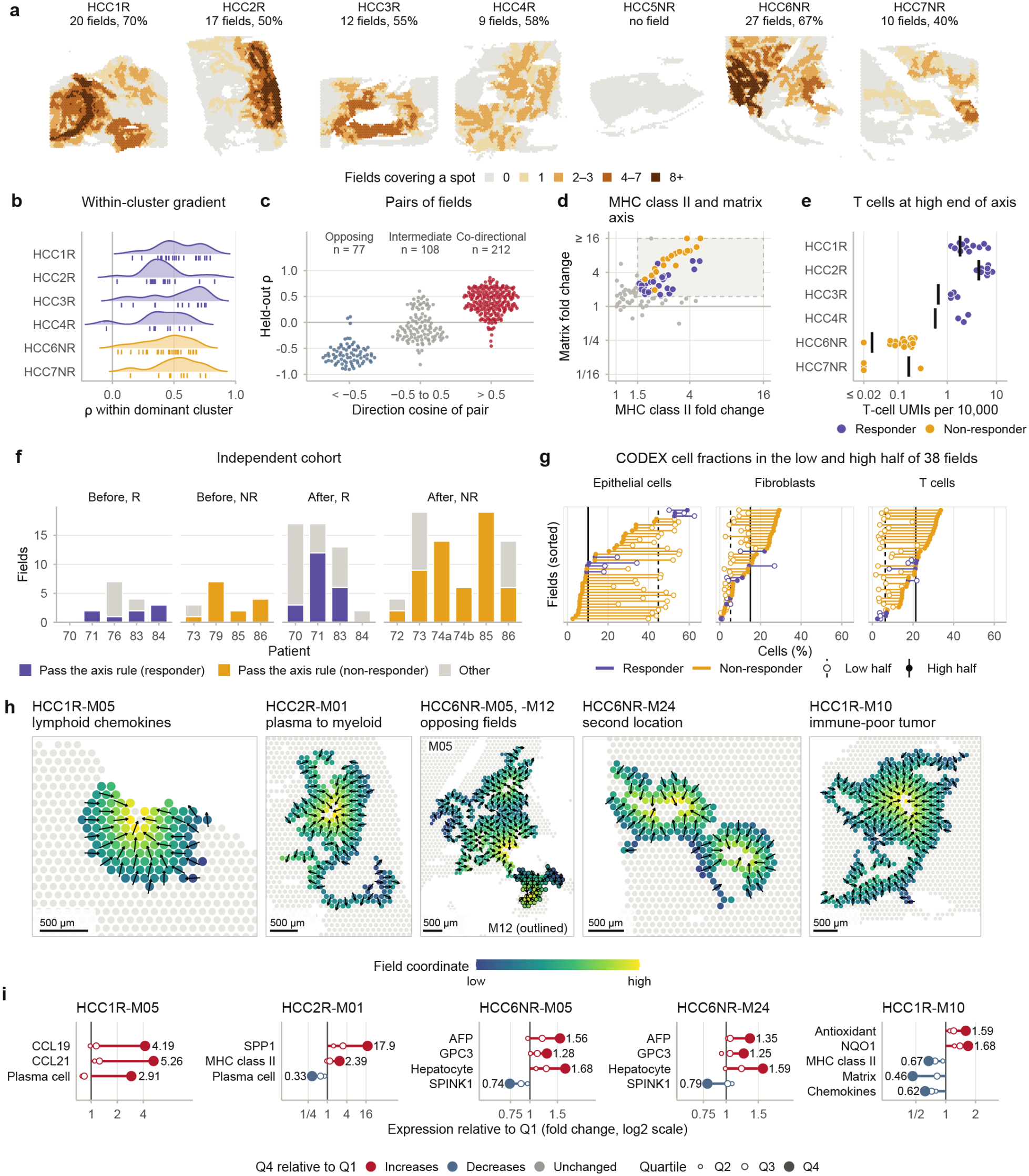
GeneField analysis of hepatocellular carcinomas resected after neoadjuvant cabozantinib and nivolumab. **a**, Number of gene fields covering each spot after merging similar reported triplets in each section. Labels, number of fields and percentage of spots covered. **b**, Spearman correlation (ρ) between the UMI share of the genes of a field and the field coordinate, on the held-out spots of its dominant spot cluster, by section (n = 92 fields; 91 positive). **c**, Pairs of fields sharing at least 30 spots (n = 397), grouped by the mean cosine between their direction fields: ρ, on shared held-out spots, between the coordinate of the first field and the UMI share of the genes specific to the second field; ρ is negative for 75 of the 77 opposing pairs and positive for 201 of the 212 co-directional pairs. **d**, Fold change of MHC class II and matrix markers between the lowest and the highest quartile of the field coordinate, read in the direction in which MHC class II markers increase; shaded area, both at least 1.5-fold (46 fields); gray, other fields. Three fields without matrix transcripts in one quartile are not shown. **e**, T-cell markers at the high end of the oriented field coordinate for the 46 fields in **d**; vertical bars, T-cell markers of the whole section. **f**, Independent cohort: number of fields in each sample before or after treatment (157 fields in 18 of 19 samples; R, responder; NR, non-responder); 74a and 74b, two windows of one section. **g**, Fraction of epithelial cells, fibroblasts, and T cells among the CODEX-imaged cells in the low and the high half of the field coordinate (n = 38 fields); vertical lines, medians. Between the two halves, the fraction of epithelial cells decreases in 37 fields, and those of fibroblasts and T cells increase in 33 and 36. **h**, Example fields; arrows, direction at every third spot. **i**, Expression of marker genes and marker sets along the fields in **h**, relative to the first quartile of the field coordinate.

We next evaluated the relationship between the fields and the four annotated regions. Most fields (93%) spanned both a cancer region and either SMSR or LAR. For cancer-cell fields, the fraction of spots in NCR or ICR rose from 56% in the lowest quartile of the field coordinate to 94% in the highest, and the NCR fraction among these spots rose from 41% to 90%. Contractile and fibroblast fields showed corresponding shifts toward SMSR (in 10 of 11 patients each), and B-cell fields toward LAR (Fig. 4e). The tissue images provided an independent reference because smooth muscle stains weakly with hematoxylin. In the direction of increasing contractile gene expression, hematoxylin optical density decreased in all ten patients and the hematoxylin fraction reduced in eight patients (Supplementary Fig. 6). Because most fields crossed region boundaries, we tested whether expression also increased along a field among spots of a single annotated region. In 42 cancer-cell fields, gene-group expression increased with the field coordinate within both ICR and NCR (Supplementary Fig. 4c). The change from the mucous-cell-rich ICR to the CEACAM-expressing NCR was therefore gradual along these fields. Across all field types, gene-group expression increased along the field coordinate within the dominant annotated region in 99% of fields (median Spearman ρ = 0.58). Within the dominant expression cluster, the corresponding proportion was 95% (Fig. 4f). In withheld tiles, signed agreement was 0.24 for neighboring spots in the same annotated region, compared with 0.27 for all pairs (Fig. 4d). After adjustment for sequencing depth, annotated region, and estimated cell-type composition, signed agreement for all pairs fell to 0.08 and remained positive in 12 of 15 patients (adjusted P = 0.004, Supplementary Fig. 5).

**Figure 6:**
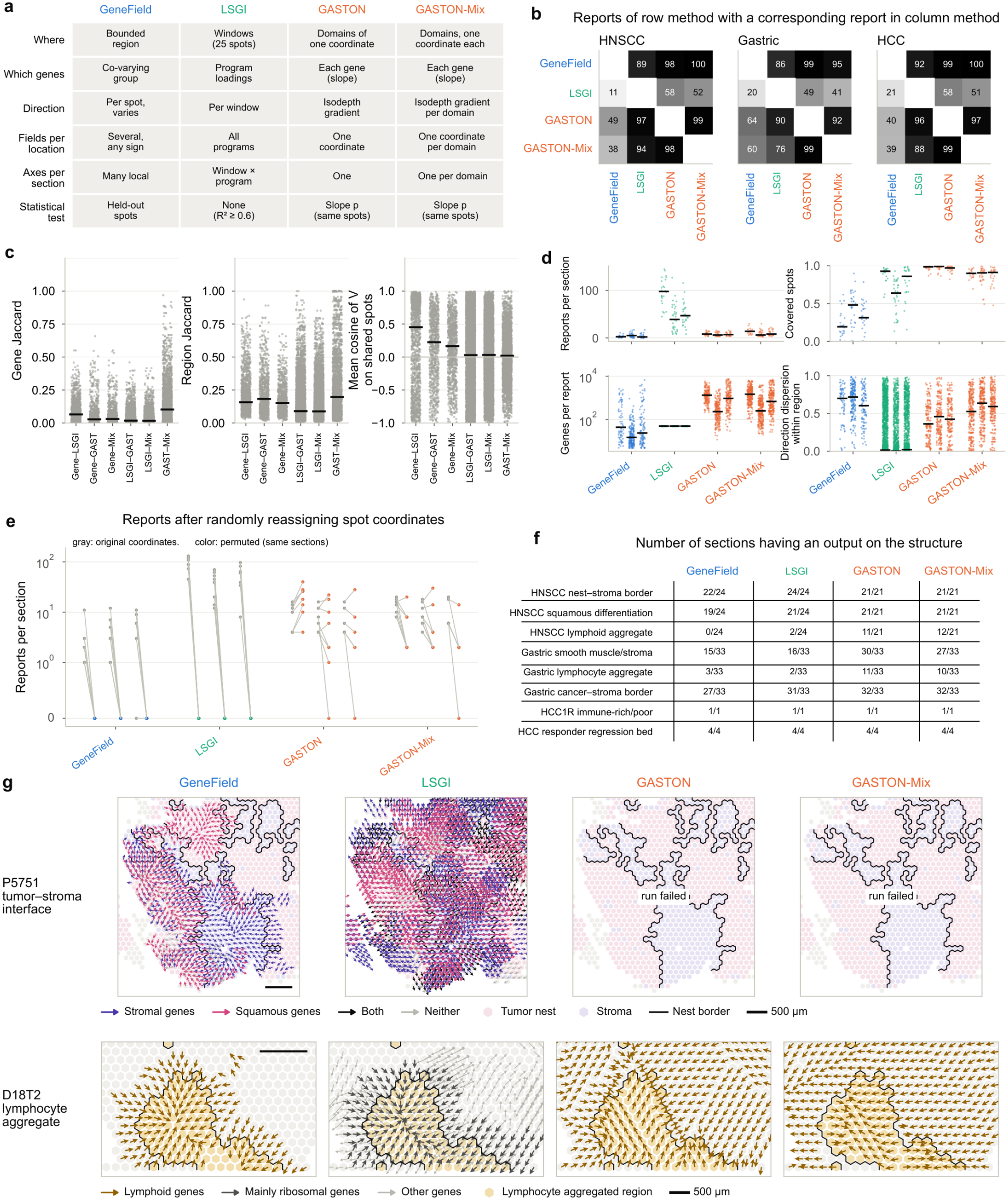
Comparison of GeneField with three existing methods on the three tumor datasets. **a**, Output of each method. In the tumor comparisons, one GeneField report corresponds to one gene field after merging similar triplets. **b**, Percentage of the reports of the row method that have a corresponding report (at least 30 shared spots, and at least three shared genes or half of the smaller gene group) in the column method, by dataset. **c**, Gene Jaccard index, region Jaccard index, and mean cosine between the two directions on the shared spots, for corresponding reports of each pair of methods; bars, medians; Gene, GeneField; GAST, GASTON; Mix, GASTON-Mix. d, Number of reports per section, fraction of spots covered by at least one report, number of genes per report, and circular dispersion of the direction within a report, in the head and neck, gastric, and hepatocellular carcinoma datasets (left to right within each method); bars, medians. **e**, Number of reports per section before and after random reassignment of the spot coordinates, in 23 sections (22 for GASTON and GASTON-Mix, which produced no output on one section); lines join the same section. **f**, Number of sections in which a method has an output on each of eight known structures, out of the sections in which the method produced output. **g**, Output of each method at the tumor-stroma interface of head and neck section P5751 and at a lymphocyte aggregate of gastric section D18T2. Arrows point toward increasing expression; background, annotation of the original studies.

As in the head and neck tumors, pairs of overlapping fields marked interfaces. In this dataset, genes unique to one field tended to increase along a co-directional partner’s coordinate and decrease along an opposing partner’s (Fig. 4g). Most opposing pairs linked an epithelial field to a stromal or immune field (Supplementary Fig. 4d). For example, in D18T2, local vectors pointed into a lymphocyte aggregate from all sides (Fig. 4h,i). Expression of the B-cell markers *MS4A1* and *CD79A* and the lymphoid chemokine *CCL19* increased 19-, 5.1-, and 9.6-fold toward the aggregate. This radial pattern delineated the aggregate without using the original tissue labels. In D01T2, the smooth-muscle genes *ACTG2, MYH11*, and *DES* increased 2.6-3.3-fold along a field that crossed from ICR into SMSR, and their expression already rose within ICR. The field described a gradual transition from tumor into smooth muscle. At the edge of an intestinal-type tumor (D27T3), a field of five genes included the gastric secretory genes *PGC* and *TFF2*, which increased 2.6-fold along it (Fig. 4h,i). In contrast, expression of five enterocyte markers outside the gene group fell to 45% of its level in the lowest quartile. In single-cell data from the same patient, the five genes of the field were co-detected mainly in cancer cells. In the spatial data, the expression gradient persisted after adjustment for estimated cell-type composition. The field therefore ordered gastric-type and intestinal-type differentiation within one tumor.

In summary, the reported triplets predicted expression differences at withheld locations and agreed with cell types, annotated regions, and tissue images that GeneField did not use. The fields also captured gradual changes within annotated regions and expression clusters, which a division of the tissue into domains does not describe.

### GeneField delineates immune-stromal fronts and gradients of tumor gene expression in hepatocellular carcinoma after neoadjuvant immunotherapy

We analyzed seven Visium sections of hepatocellular carcinoma (HCC) resected after neoadjuvant cabozantinib plus nivolumab [37, 38]. Four patients had a pathologic response (HCC1R-HCC4R) and three did not (HCC5NR-HCC7NR). GeneField reported 141 triplets in six sections except HCC5NR, with a median of 268 spots, and merging them yielded 95 gene fields covering 40-70% of the spots in those sections (Fig. 5a and Supplementary Fig. 7a). We found that individual fields typically spanned several expression clusters (Supplementary Fig. 7b). Within the dominant cluster, gene-group expression increased with the field coordinate in most fields (Fig. 5b). At shared spots, genes unique to one field generally increased along the coordinate of a co-directional partner and decreased along that of an opposing partner (Fig. 5c).

In HCC2R, a hepatocyte field opposed eight immune or matrix fields, which could mark the interface between residual parenchyma and immune infiltrates (Supplementary Fig. 7c). Immune infiltrates and fibrotic tissue replace tumor tissue in regression beds after neoadjuvant PD-1 blockade [39]. We therefore asked whether MHC class II and matrix genes increased together across patients and whether these gradients extended into T-cell-rich tissue. We selected 46 fields across six sections in which both MHC class II and matrix markers increased at least 1.5-fold toward the same end (Fig. 5d). We oriented each field coordinate toward the end rich in MHC class II and matrix markers. Hepatocyte marker expression fell by more than 30% in 78% of fields from responders and 32% from non-responders (Supplementary Fig. 7d). At the marker-rich end, T-cell markers reached 1.2-8.3 UMIs per 10,000 in responder fields and at most 0.29 in non-responder fields (Fig. 5e). The gradient occurred in both response groups, but only responder fields extended into T-cell-rich tissue, consistent with whole-section T-cell levels. In responders, most of these fields combined loss of hepatocyte markers with gain of matrix, MHC class II, and T-cell markers, as expected for a regression bed. In non-responders, most fields retained hepatocyte markers and had few T-cell transcripts, consistent with matrix-rich tissue next to viable tumor.

The MHC class II-matrix gradient recurred in an independent cohort of 11 patients with HCC profiled using Visium CytAssist before or after immunotherapy [40]. We obtained 157 fields across 18 samples (Fig. 5f). The CytAssist probe set lacked HLA genes, so we used *CD74* and *CIITA* as MHC class II markers (Methods). The same fold-change criterion selected 99 fields, with at least one in every patient. Co-registered CODEX protein imaging allowed us to measure cell composition along the oriented field coordinate in 38 selected fields from nine patients. We compared cell fractions between the lower and upper halves of each field coordinate. Toward the end enriched in MHC class II and matrix markers, epithelial cell fractions generally decreased, whereas fibroblast and T-cell fractions increased in most fields (Fig. 5g and Supplementary Fig. 7e). Because 20 of these fields came from one patient, we also summarized the fields by patient. From the lower to the upper half of the coordinate, the median T-cell fraction rose from 6% to 22% and the median epithelial fraction fell from 36% to 14% (Supplementary Fig. 8a). Protein imaging thus supported the spatial changes in cell composition. The gradient led from epithelial tumor tissue into stroma rich in fibroblasts and T cells. HLA-DR protein intensity showed no consistent change along the same fields (Supplementary Fig. 7e). Unlike in the first cohort, T-cell marker expression at the marker-rich end overlapped between responders and non-responders.

Individual fields in the first cohort also localized candidate immune niches. The chemokines *CCL19* and *CCL21* and lymphotoxin contribute to the organization of tertiary lymphoid structures [41], whose formation was associated with response in this trial [42]. In HCC1R, a field containing *CCL19, CCL21*, and *LTB* had 80% of its spots within the annotated immune-rich area. The two chemokines increased 4.2- and 5.3-fold along this field and plasma-cell markers 2.9-fold (Fig. 5h,i). The field located a candidate tertiary lymphoid structure in a responder. In HCC2R, a field containing *SPP1, FN1*, and MHC class II genes extended from a plasma-cell zone into myeloid tissue. *SPP1* expression rose 18-fold and MHC class II markers 2.4-fold while plasma-cell markers declined to 33% (Fig. 5h,i). *SPP1*-positive macrophages have been reported to form a barrier that limits T-cell entry in HCC [4]. The field localized a candidate myeloid niche. Of the 20 fields in HCC1R, ten had at least 10% of their spots in the annotated immune-rich area only and eight in the immune-poor area only (Supplementary Fig. 8b). In the immune-poor area of HCC1R [38], another field was enriched for the NRF2 antioxidant pathway (Supplementary Figs. 7f and 8b), which protects cells from oxidative stress [43]. Antioxidant markers increased 1.6-fold as MHC class II, matrix, and lymphoid chemokine markers decreased to 46-67% (Fig. 5h,i). Within the immune-poor area, this field pointed toward tumor tissue with higher antioxidant gene expression and weaker immune and stromal signals.

GeneField also resolved opposing gradients within malignant tissue. HCC6NR consisted almost entirely of tumor, and one field comprised 232 genes, including *AFP, GPC3, ALB*, and other hepatocyte genes. Along its coordinate, *AFP* increased 1.6-fold and hepatocyte markers 1.7-fold, whereas *SPINK1*, which was not a member of the gene group, decreased to 74% (Fig. 5h,i). A second field, whose gene group included *SPINK1*, overlapped the first field. Their local directions were opposed at shared spots (cosine -0.70). Along the second field’s coordinate, *SPINK1* increased 1.35-fold and *AFP* decreased to 70%. The two fields thus highlighted the *AFP*-high and *SPINK1*-high ends of the same spatial axis. We also observed opposing changes in *AFP* and *SPINK1* at a second site in HCC6NR (Fig. 5h,i). *SPINK1* marks a secretory tumor state linked to treatment resistance [44-46]. High *AFP* usually marks a progenitor-like subclass of HCC [47]. Here, *AFP* increased together with markers of hepatocyte function (Supplementary Fig. 9), whereas the progenitor marker *EPCAM* changed little (0.89-1.03-fold). We therefore refer to the *AFP*-high end as hepatocyte-like. The tumor of this non-responder thus contained a continuous spatial axis from hepatocyte-like tissue to tissue in the *SPINK1*-high state linked to treatment resistance.

Together, these analyses showed that fields reported by GeneField can be compared across patients, cohorts, and platforms, and these fields could reveal tumor microenvironments.

### GeneField and existing methods report different information on three real datasets

We compared how GeneField, LSGI, GASTON, and GASTON-Mix described the same tissue structures. The comparison covered 83 samples, including 24 head and neck, 33 gastric, and seven HCC sections, plus 19 samples from the independent HCC cohort. Because the true gradients in these tissues are unknown, we compared the spatial extent, gene membership, and directions of the reports (Methods). For GeneField, we counted each gene field after merging as one report. For the other methods, we converted the outputs to regions, gene groups, and directions using the same rules as in the simulations. The four methods differed in the scale at which they described expression gradients (Fig. 6a). GeneField linked each gene group to a region and a direction vector at each spot in that region. LSGI estimated a direction for each gene program within a local window. GASTON inferred a coordinate for the whole section and GASTON-Mix inferred one for each component of a mixture model.

We matched reports by overlap in spots and genes (Methods). Across datasets and comparators, 86-100% of GeneField reports had a corresponding report from the other method (Fig. 6b). The converse was less common. For example, 11-21% of LSGI reports had a match in GeneField. Even corresponding reports often shared only a small fraction of their genes and regions (Fig. 6c). Across method pairs, median Jaccard indices ranged from 0.02 to 0.10 for genes and from 0.09 to 0.20 for regions. Directions agreed most closely between GeneField and LSGI, which both estimate local gradients (median cosine 0.45). Across datasets, GeneField yielded a median of 2-5 fields per section, covering 19-48% of the spots (Fig. 6d). The median field size was 281 spots, and the median gene group contained 20 genes. LSGI produced many smaller reports, with a median of 39 spots each. GASTON and GASTON-Mix covered 90-99% of the spots in a section and included a median of about 680 genes per report. Within individual reports, local directions varied most widely for GeneField. Median directional dispersion was 0.69 for GeneField and 0.01 for LSGI, which assigns a single direction to each program within a window. To assess how the reports depended on spatial arrangement, we selected 23 sections for a coordinate permutation experiment (Methods). We randomly reassigned spot coordinates within each section and reran all four methods. GeneField and LSGI made no reports after shuffling. GASTON and GASTON-Mix still produced 271 and 128 reports of genes with significant slopes along their inferred coordinates, against 190 and 248 with the original coordinates (Fig. 6e).

We then examined eight tissue structures defined in advance using published annotations and marker genes (Fig. 6f and Methods). We counted a structure as covered when a report overlapped at least 30 of its spots and included a marker gene where markers were defined. All four methods frequently covered the nest-stroma border and squamous differentiation in head and neck tumors, the gastric cancer-stroma border, and HCC regression beds. At the nest-stroma border, GeneField returned a median of two fields per section, whereas LSGI produced about 40 window reports. GASTON and GASTON-Mix more often produced reports on gastric smooth muscle and stroma. They also reported more frequently on lymphoid structures, which occupied a median of only 50-68 spots per section. Because the four methods covered different fractions of each section, these counts describe overlap with known structures and cannot establish comparative accuracy.

The two opposing gradients in P5751 illustrate how these differences affected the description of a single interface (Fig. 6g). GeneField represented the squamous differentiation and stromal programs as two fields that overlapped at 285 spots. The stromal genes *COL1A1, COL3A1*, and *POSTN* increased away from the nest, whereas *SPRR1B, SPRR3*, and *IVL* increased toward its interior. LSGI also detected both programs with opposing directions. Describing the same interface required selecting and combining 12 window reports according to their genes. GASTON and GASTON-Mix did not complete on this section because their dimension reduction diverged numerically.

In gastric section D18T2, one gene field spanned 188 spots and included 287 genes, among them *MS4A1, CD79A, CCL19*, and *CXCL13* (Fig. 6g). The local direction vectors pointed toward the annotated lymphocyte aggregate at all 188 spots (mean cosine 0.96 with the gradient of signed distance to its boundary). LSGI reported a similar direction at 176 spots. Ribosomal genes accounted for 80% of that program, which contained no lymphoid markers. GASTON and GASTON-Mix reported lymphoid genes in larger groups, with directions pointing toward the aggregate at 69% and 61% of the spots, respectively. The methods could thus agree on the local direction while assigning different genes to the gradient.

## Discussion

GeneField jointly identifies a connected region, a group of genes, and a direction field that points toward increasing group expression at each spot. In head and neck tumors, overlapping fields resolved opposing expression gradients along curved tumor-stroma interfaces. In gastric cancer, local directions predicted expression differences between neighboring spots withheld from both discovery and confirmation. In hepatocellular carcinoma, independent protein imaging linked a recurring transcriptional gradient to spatial changes in cell composition.

These findings illustrate why the spatial extent of a gradient matters for interpreting gene expression. Lists of spatially variable genes [8-13] identify genes that vary across tissue, while spatial domains [16-20] delineate regions of similar expression. A tissue-wide coordinate [24-26] can describe graded variation when one axis dominates a section. Yet two programs can occupy the same region and increase in opposite directions, even as both directions change along a curved boundary. A local plane can predict expression differences for a specified gene group, as the gastric cancer analysis showed. By jointly inferring the genes, region, and local directions, GeneField can locate overlapping gradients without a predefined marker set. Comparing directions at shared spots distinguishes programs that increase together from those that increase toward opposite sides of an interface. The scalar coordinate reconstructed from each direction field lets us trace the expression of genes outside the group, such as *SPINK1* in hepatocyte-like fields.

GeneField achieved high precision in simulations, but sensitivity declined for weak gradients. At the weakest simulated gradient, GeneField recovered 38% of programs. Most missed programs across the benchmark lacked a compatible candidate before confirmation, primarily because too few member genes were recruited. Relaxing the held-out tests alone would leave these programs undetected. A promising way to improve sensitivity is to recruit more genes with weak but consistent gradients during discovery. Alternatives to spatial splitting, such as count splitting [48] or aggregation across several splits, could use the data more efficiently but require additional distributional assumptions or combination rules.

The held-out tests assume that the basis fixed during discovery can represent the log-rate surfaces and that errors at different locations are independent. Residual spatial correlation would make neighboring locations partly redundant and could inflate the type I error rate. In particular, nearby discovery and confirmation spots may share technical variation even when the two sets contain no spots in common. GeneField measures expression as a proportion of the total counts at each location. As the difficult null simulations illustrate, spatial variation in capture efficiency or ambient RNA can generate gradients in these proportions even when biological expression rates are constant.

Visium spots contain several cells. Spatial expression gradients can reflect variation in cell-type composition, differences in expression within a cell type, or both. In gastric cancer, adjustment for cell composition, sequencing depth, and annotated region reduced agreement in withheld tiles. A spatial gradient alone cannot establish a transition between cell states. Deconvolution [49-51] and single-cell spatial measurements can help distinguish these contributions.

Co-registered protein measurements offer a way to examine which cell populations contribute to a transcriptional gradient. In HCC, the MHC class II-matrix gradient recurred across cohorts, although T-cell marker expression at its high end did not consistently distinguish treatment response groups. The consistency of a gradient across samples and its association with a clinical outcome therefore require separate evaluation. Comparing spatial expression profiles with independently inferred differentiation trajectories could help determine how cell states vary across tissue compartments. Aligning fields across sections and patients would let us ask whether the same programs recur at a given interface. Local directions would then show whether those programs increase toward the same tissue compartment across samples.

## Methods

### Overview of GeneField

GeneField detects spatial gene fields, that is, groups of genes whose expression changes in a common direction across a connected tissue region. Each candidate is a triplet (*R, G, V)* consisting of a connected region *R* of spatial locations, a gene group *G*, and a direction field *V* ∈ ℝ^|*R*|×2^ that assigns a unit vector to every location in *R*. Each vector points in the local direction of increasing group expression. Because this direction can vary across the region, *V* can describe curved or radial patterns as well as linear trends. Each member *g* ∈ *G* has a positive weight *w*_*g*_, with 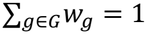, that determines its contribution to the group response, the weighted sum of member counts (equation (14)).

Because *R, G* and *V* are learned from the data, testing them on the same expression values would be circular. GeneField therefore divides the spatial locations into a discovery set *D* and a held-out set *H*. Every step that defines a candidate uses expression in *D* only; expression in *H* is used once to test the frozen candidates. Only triplets that pass the confirmation rule are reported.

The analysis has five stages. (i) Discovery gradients and initial domains: we estimate a local expression gradient for every gene and location from *D*, and partition the slice into small connected domains that serve as starting regions. (ii) Candidate generation: within each starting region, a negative binomial model with one shared spatial field proposes gene groups, the discovery gradients of each group delimit a connected region and its direction field, and redundant candidates are removed, leaving at most 200. (iii) Candidate refinement and confirmation preparation: the shared-field and region-growth procedures are repeated once for the highest-ranked candidates, using their current regions as starting regions. The group response is then fitted on *D* to construct a compact basis for confirmation, with its region, gene group, and direction field fixed. (iv) Freezing the confirmation family: every successfully prepared candidate enters the family, still without using *H*. (v) Confirmation: on *H*, we refit the group and member fields of each candidate in its fixed basis, test whether the group field is aligned with *V* and exceeds a minimum amplitude, and assess member alignment with *V*. Group tests are adjusted across the frozen family by Benjamini-Hochberg (BH), and member tests are adjusted within each frozen gene group by BH. Reporting a triplet requires a significant group test and a strict majority of significant member tests.

#### Notation

Indices *i* and *j* denote locations, *g* and *h* denote genes, and |*A*| is the number of elements of a set *A*. The local gradients used for region construction, including its repetition during refinement, are measured per basic spacing unit *d* (defined below). Fields estimated from held-out data measure changes in log rate per 100 µm. Vector fields are compared in two ways throughout. For two fields *F =* (*F*_*i*_)_*i*∈*A*_ and *F*′ *=* (*F*′_*i*_)_*i*∈*A*_ on a set of locations *A*, the whole-field cosine is

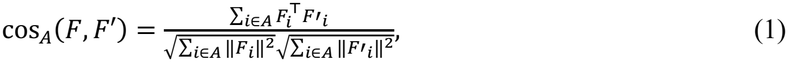

which is set to 0 when either field is zero everywhere. Each location contributes in proportion to the magnitudes of the two fields, so locations with strong gradients dominate; the whole-field cosine is therefore not an average of location-wise cosines. When *F*′ *= V* is a unit direction field, the second sum in the denominator equals |*A*|. For two unit direction fields *V* and *V*′ on regions *R* and *R*′, the mean signed direction cosine over their shared locations is 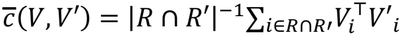.

### Data preparation

#### Inputs

The inputs are a raw count matrix 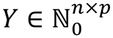, spatial coordinates *C* ∈ ℝ^*n*×2^ in micrometers, and optional positive exposures 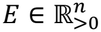, where *n* and *p* are the numbers of locations and genes and *Y*_*ig*_ is the count of gene *g* at location *i*. Exposures enter count models as offsets. By default, each exposure is the observed total count over all input genes at that location, before any discovery panel is selected. This defines fields of relative expression within the input panel. Independently supplied exposures can instead represent sampling depth or known measurement efficiency, in which case fields are interpreted per unit supplied exposure.

#### Discovery and held-out sets

We split the locations into *D* and *H* such that both sets cover the whole slice. Locations are visited in random order, and each location that has not yet been assigned is paired with its nearest unassigned neighbor. The two members of each pair are randomly allocated to different sets, and a final unpaired location, if any, is allocated at random. Each set therefore contains approximately half of the locations. The split depends only on the coordinates and a fixed random seed, not on expression.

#### Estimation of local expression gradients

In the discovery stage, we describe how each gene changes locally by a gradient estimated from discovery locations. These gradients determine which locations can belong to initial and candidate regions, and they are combined across the members of a gene group to construct candidate regions (see “Construction of candidate regions”). The same estimates are retained when region growth is repeated during candidate refinement.

Let *d* be the median distance from a location to its nearest neighbor, which we call the basic spacing, and define dimensionless coordinates 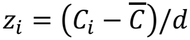, where 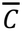 is the mean coordinate of all locations. We compute exposure-adjusted rates *X*_*ig*_ *= Y*_*ig*_/*E*_*i*_. Because overall expression differs widely between genes, the rates of each gene are multiplied by the scale

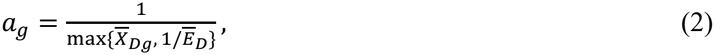

where 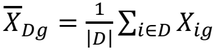 and 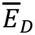 is the mean exposure in *D*. Multiplying by *a*_*g*_ expresses the rates of each gene relative to its mean, so that genes are comparable when their gradients are combined. The floor 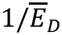, which is the rate corresponding to one count at the mean exposure, prevents very sparse genes from receiving large scales. The same scales later define the gene weights of the group response (equation (14)).

For each target location *i*, in *D* or *H*, we fit a weighted local plane to the rates of discovery locations within 3.5*d* of *i*. The plane has an intercept and the two coordinate offsets from *i* as predictors, and observations are weighted by a Gaussian kernel with bandwidth 2*d*. The fitted intercept estimates the local rate, and the two slopes estimate its change along the two coordinate axes. Because these weighted least-squares estimates are linear in the responses, they define an intercept operator *L*_0_ and two slope operators *L*_*x*_ and *L*_*y*_, each an *n* × |*D*| matrix applied to discovery rates. A location has a valid gradient when at least six discovery locations lie within the radius and the weighted information matrix of the local fit has a condition number of at most 10^*7*^ ; otherwise its operator rows are set to zero. The scaled discovery gradient of gene *g* at location *i* is

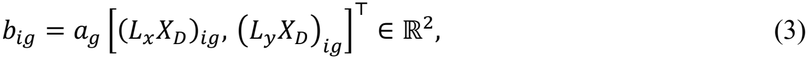

where *X*_*D*_ contains the rows of *X* for discovery locations. It measures the scaled change in rate per spacing unit. Locations without a valid gradient have *b*_*ig*_ *=* 0 for every gene and cannot enter a candidate region.

### Initial domain detection

To start the search for gene groups at many places across the slice, we partition the slice into small, spatially connected domains with similar expression. Domain features use expression in *D* only. Discovery counts are divided by their exposures, multiplied by the median discovery exposure, and transformed by log(1 + *x*). We select up to 200 genes whose transformed values have the highest variance across discovery locations and compute up to 20 principal components from them. Every location, including held-out locations, then receives a feature vector by averaging the principal-component scores of discovery locations within 3.5*d*, using Gaussian weights with bandwidth 2*d*; a location without discovery locations within this radius takes the scores of its nearest discovery location. This log-normalized representation is used only to define domains, whereas all subsequent steps model raw counts.

Spatial connectivity is defined by an undirected graph that links locations separated by at most 1.3*d*; the same adjacency graph is used for every later connectivity decision. Within each connected component of this graph, Ward hierarchical clustering, constrained so that only adjacent clusters can merge, groups locations with similar features. We cut the hierarchy of a component with *n*_*c*_ locations into ⌈*n*_*c*_/60⌉ blocks and recursively split any block with more than 120 locations into its two child clusters. A block with fewer than 12 valid-gradient locations is then merged with the adjacent block that has the smallest Ward merge cost,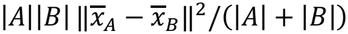 for blocks *A* and *B* with mean feature vectors 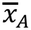 and 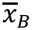, provided that the merged block contains at most 120 locations. Merging is repeated until no eligible merge remains. The resulting blocks are connected, do not overlap, and together cover the slice.

The valid-gradient locations of each block form an initial region *R*_0_, and blocks with fewer than 12 such locations are not used. *R*_0_ only determines where shared expression patterns are learned. The region of the final candidate is determined by the gradient support of its gene group and can extend across block boundaries.

### Discovery of gene groups from shared spatial expression fields

Within each initial region, we search for genes that share a spatial expression pattern. We describe the pattern by a smooth scalar surface, the potential *ψ*, which every member follows with its own non-negative loading. The gradient of *ψ* then gives the common direction of change, and the loadings indicate which genes belong to the group. In this section, we define the model, obtain starting potentials from gene-by-gene fits, fit the shared model, and select members.

#### Local window and model

For an initial region *R*_0_ with mean coordinate 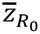, the fitting window *W* comprises the discovery locations within 6.*7*5*d* of 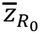. The window is circular, may extend beyond *R*_0_ and must contain at least 30 locations. We use local coordinates 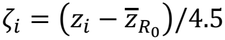, so that the window corresponds to ‖ζ_*i*_‖ ≤ 1.5, and the quadratic basis 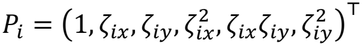, whose last five entries form *P*_*i*,−0_ ∈ ℝ^5^. Genes with at least three counts in *W* are analyzed, and at least five such genes are required. The shared-field model is

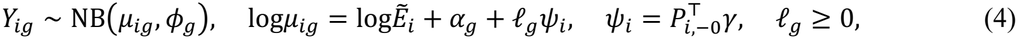

where 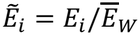 is the exposure divided by its mean over *W, α*_*g*_ is a gene-specific baseline, *l*_*g*_ is a non-negative loading, *γ* ∈ ℝ^5^ contains the shared spatial coefficients, and the negative binomial (NB) variance is 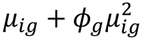. A gene with *l*_*g*_ > 0 increases along the gradient of *ψ*, and the non-negativity constraint ensures that all members change in the same direction. Each gene is also fitted without the shared constraint, by the independent quadratic model

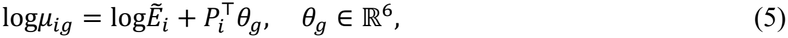

whose fits provide the starting potentials and, later, a direction check for each member. Dispersions are estimated by moments under a constant-rate model, with expected counts 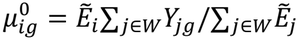, and shrunk toward their median across analyzed genes:

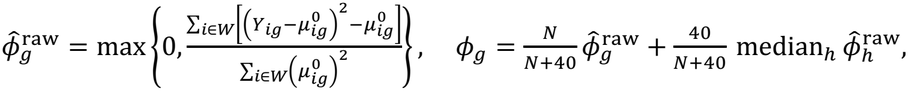

where *N =* |*W*|; *ϕ*_*g*_ is then restricted to [0.01,2]. The dispersions are held fixed in all fits of this section. We estimate *θ*_*g*_ by Fisher scoring with a ridge penalty of 0.02 on its five spatial coefficients *θ*_*g*,−0_ ∈ ℝ^5^, and use the corresponding 5 × 5 block of the inverse penalized information as their working covariance 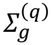.

#### Starting potentials

To find patterns shared by many genes, we compare the quadratic fields of different genes through the gradients that they induce over *R*_0_. Let ∂*P*_*i*_ ∈ ℝ^2×5^ contain the derivatives of the five entries of *P*_*i*,−0_ with respect to ζ at location *i*, so that ∂*P*_*i*_*θ*_*g*,−0_ is the gradient of the fitted log mean of gene *g* at *i*. The matrix

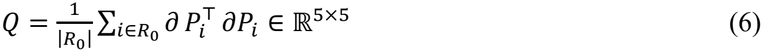

converts coefficients into regional gradient energy. For coefficient vectors *θ* and *θ*′, *θ*^Τ^*Qθ* is the mean squared gradient over *R*_0_ of the corresponding quadratic field, and 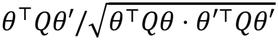 is the whole-field cosine (1) over *R*_0_ between the two fields. Comparisons through *Q* therefore account for the actual shape of *R*_0_; *Q* depends on geometry only. For stable square roots, we use 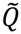, obtained by flooring the eigenvalues of *Q* at 10^−8^.

Next, the coefficients of each gene are standardized by their uncertainty. The gradient standard error 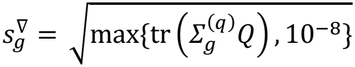 is the root-mean-square (RMS) gradient over *R*_0_ of a field whose coefficients follow the working covariance, and the standardized profile

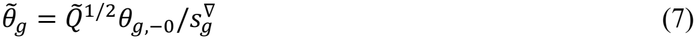

has a norm close to the ratio between the RMS gradient of the gene over *R*_0_ and its gradient standard error. Profiles with a norm above 4 are rescaled to norm 4, which limits the influence of individual very strong genes. Stacking the profiles as rows gives a matrix *U*, and the uncentered 5 × 5 cross-product matrix *M*_init_ *= U*^Τ^*U* summarizes gradient patterns that recur across genes. Its three leading eigenvectors *q*_1_, *q*_2_, *q*_3_ provide up to three starting patterns per initial region; this limit applies to each initial region, not to the number of events in a slice. An eigenvector is defined only up to sign, whereas the loadings in model (4) are non-negative. We therefore orient each *q*_*k*_ such that the summed excess of positive projections, 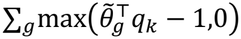, is larger than for −*q*_*k*_. The corresponding starting coefficients are 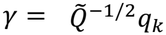.

#### Fitting the shared field

From each starting pattern, we fit model (4) twice on the same window. Each fit runs five rounds that alternate between the loadings and the shared coefficients. Loadings are initialized as the projections of the independently fitted quadratic fields of the genes onto the current potential, truncated at zero. Within a round, the loading and baseline of each gene receive four Fisher-scoring updates, in which the loading increment is reduced by 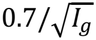, where *I*_*g*_ is the loading information after adjustment for the baseline, and the loading is truncated at zero. This soft thresholding sets to exactly zero the loadings of genes that do not follow the potential, as judged on the scale of their own standard errors, and thereby limits the recruitment of flat genes without a gene-level significance test. The shared coefficients *γ* then receive one Fisher-scoring update of the joint likelihood with a ridge of 0.02. Finally, the potential is rescaled to unit centered RMS over *W* and the loadings are rescaled reciprocally, which leaves the fitted means unchanged. A fit fails if fewer than five genes keep a positive loading. The first fit gives the comparison potential *ψ*^(1)^, with coefficients *γ*^(1)^. The second fit starts from *γ*^(1)^ with re-initialized loadings and baselines, and gives the potential *ψ*^(2)^ and loadings 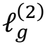 used to assess membership.

#### Membership

To decide whether a gene follows the fitted pattern, we compare its loading with its estimation noise. For each analyzed gene, we estimate an unconstrained loading 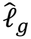 on the centered potential *ψ*^(2)^, using at most 12 joint updates of baseline and loading, and its standard error 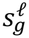 from the baseline-adjusted information. Across all analyzed genes in the window, the loadings are modeled by the heteroscedastic two-component mixture

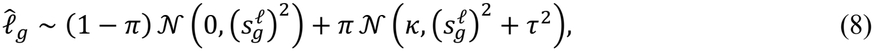

which consists of a null component centered at zero and a positive component with mean *κ* > 0 and additional variance τ^2^ ≥ 0. The prevalence π is restricted to [0.002,0.35], the positive component is not truncated, and no prior group size is used. We estimate the parameters by expectation-maximization from three starts, with *κ* initialized at the 80th, 95th, and 99th percentiles of the positive loadings. Each start runs for at most 60 iterations and stops when the log-likelihood changes by less than 10^−6^, and the fit with the highest likelihood is retained. If fewer than five loadings are positive, no gene is selected. The posterior probability *r*_*g*_ of the positive component measures the evidence that gene *g* follows the pattern.

A gene is selected as a member when its loading 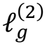 from the second fit exceeds 10^−8^, its posterior probability *r*_*g*_ is at least 0.5, and its own quadratic field from model (5) is aligned with the comparison potential. For the last criterion, the whole-field cosine over *R*_0_ between the two fields, 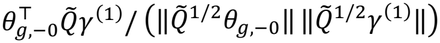, must be at least 0.35; this checks the direction of each member with a field fitted without the shared constraint. A group requires at least five members, and a group identical to one obtained from another starting pattern is not repeated. These criteria select candidates; the evidence for each candidate comes from the held-out tests.

### Construction of candidate regions

For each proposed gene group, we next delimit the connected region in which its members change consistently, using the discovery gradients of equation (3). The gradients of the members are combined such that reliable gradients contribute more than noisy ones, the joint evidence is scored at every location, and a connected region is grown around the initial region. Finally, redundant candidates are removed.

#### Estimating gradient variance

For a discovery location *j*, let *ρ*_*jg*_ *= X*_*jg*_ − (*L*_0_*X*_*D*_)_*jg*_ be the residual from the local intercept, and let 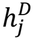 be the weight of location *j* in its own intercept fit, that is, the diagonal leverage of *L*_0_. The variance of the rate, 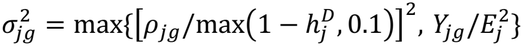, is the leverage-corrected squared residual with a Poisson floor. Propagating it through the slope operators gives the variance of the scaled gradient,

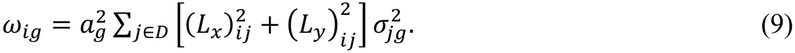

#### Region growth

At each location, the group is summarized by

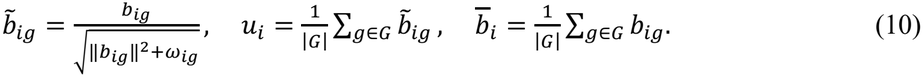

The softened gradient 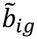 is close to a unit vector when the gradient is large relative to its noise and shrinks toward zero otherwise. Hence ‖*u*_*i*_‖ is large only when many members have reliable gradients pointing in similar directions. We call ‖*u*_*i*_‖ the coherence at *i*, and *u*_*i*_ provides the initial direction. The mean of the unsoftened gradients, 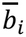, measures the size of the change of the group. On the resulting candidate region, *V*_*i*_ *= u*_*i*_/‖*u*_*i*_‖ is retained as the reference direction for confirmation.

The gradients of different members at the same location are correlated; to estimate these correlations, we calculate the residuals as 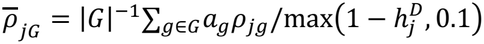, and the variance as 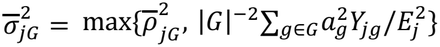. The 2 × 2 covariance of 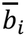 is therefore

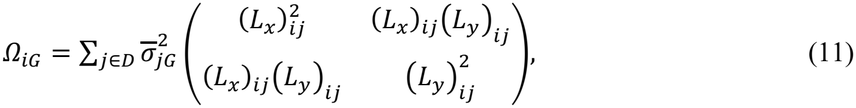

And the joint signal-to-noise ratio is

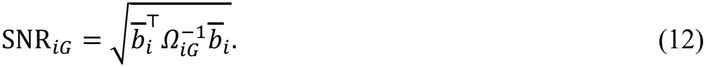

A location is eligible when 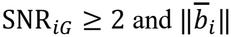 is at least 0.25 times the 25th percentile of 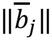 over the region. Among the connected components of eligible locations in the adjacency graph, we select the component with the largest overlap with current region. The selected component becomes the candidate region *R* if it contains at least 40 locations. We refer to this procedure as region growth and apply it once to each proposed group. We define the discovery coherence score of each candidate as

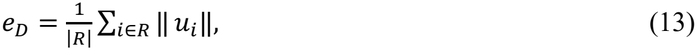

which summarizes how consistently the members point in a common direction across *R*. Candidates are ranked by 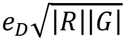, so that larger regions and gene groups rank higher at equal coherence; this ranking is used for discovery-stage redundancy removal and for choosing the candidates to refine.

Candidates proposed from different initial regions can overlap. Proceeding down the ranking, with ties kept in the order of generation, a candidate is discarded as redundant if, compared with an already retained candidate, the Jaccard index of their regions is at least 0.4, the Jaccard index of their gene groups is at least 0.5, and their mean signed direction cosine 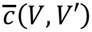 is at least 0.7.

### Refinement of candidate regions and gene groups

Candidate refinement repeats the shared-field gene-group discovery and region-growth procedures, using the current candidate region as the starting region. This reassesses the members and their spatial support with the same models and selection rules used to generate candidates.

#### Shared-field reassessment

The 20 highest-ranked retained candidates are reassessed once. For each parent, its current region *R* takes the place of *R*_0_ in “Discovery of gene groups from shared spatial expression fields”. We repeat all initialization, fitting, and member-selection steps described there, using the same quadratic basis and the same circular discovery window of radius 6.75*d*, now centered on the mean coordinate of *R*. All panel genes with at least three counts in this window are considered, including genes outside the parent group. The original loading, posterior-probability, and direction criteria select each proposed group, which must contain at least five genes.

#### Region reconstruction

Each proposed group then undergoes the procedure of “Construction of candidate regions”, with the parent region as the anchor. This reuses the initial gradients of equation (3), their working noise estimates, the adjacency graph, and all region-growth criteria, including the minimum of 40 locations. The resulting connected region and gene group form a new candidate.

The reassessed parents are retained. New candidates are screened for redundancy among themselves by the criteria of “Construction of candidate regions”, and candidates whose region and gene group are identical to an existing candidate are dropped. New and existing candidates share the budget of 200: new candidates are limited to 200 minus the number of reassessed parents, and the highest-ranked existing candidates fill the remaining places. Thus all reassessed parents remain, while lower-ranked existing candidates may be removed. Only this one reassessment pass is performed.

### Preparation of fields for confirmation

With *R, G* and *V* fixed, we prepare on *D* what the held-out tests require: gradient operators, a fitting support, a count model for the group response, and a compact basis for the held-out fits. This step does not change *R, G* or *V*.

#### Gradient operators

For each location, a plane is fitted by weighted least squares to all observed locations, in both *D* and *H*, within 210 µm, with Gaussian weights of bandwidth 150 µm and coordinates in units of 100 µm. Its two slope rows define operators *T*_*x*_, *T*_*y*_ ∈ ℝ^*n*×*n*^, which turn a log-rate surface into a gradient field in log rate per 100 µm. The operators depend on geometry only, and every location of *R* must have a valid operator row, which requires at least six neighbors.

#### Fitting support and group response

Operator rows at the edge of *R* reach beyond it, so surfaces are fitted on the support *S*, which contains *R* and every location that receives weight from an operator row of *R*. Member counts are combined into a group response with weights proportional to the discovery scales of equation (2),

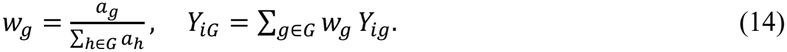

#### Count model

All subsequent fits, on *D* or *H*, have the log-linear form

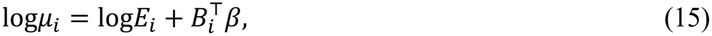

where *B*_*i*_ is the row of the basis in use at location *i*. Because *Y*_*iG*_ is non-integer and counts can be overdispersed, *β* is estimated by maximizing the Poisson log-likelihood as a quasi-likelihood with iteratively reweighted least squares. A fit is unavailable if it does not converge, is ill-conditioned, or gives any location a leverage of at least 0.8.

#### Compact basis

We first fit *Y*_*iG*_ on *S* ∩ *D* with a flexible basis: an intercept, two linear coordinate terms, and *K =* max{1, min(24, ⌊|*S* ∩ *D*|/8⌋ − 3)} Gaussian radial basis functions of width 300 µm, orthogonalized against the affine terms and whitened on *S* ∩ *D*. The fitted log-rate surface 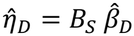 is then split into its least-squares affine part 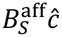, with 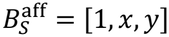, and a non-planar residual,

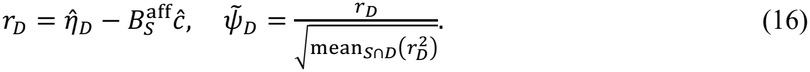

The compact basis is 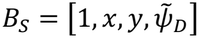, or [1, *x, y*] when *r*_*D*_ is numerically zero, and has *n*_*B*_ ∈ {3,4} columns. It reproduces 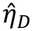 exactly, while a held-out fit can re-estimate both the planar trend and the amplitude of the non-planar shape.

The compact basis and *V* are then frozen. Candidates with an invalid operator row in *R*, fewer than 12 discovery locations in *S*, or an unavailable discovery fit or compact basis are recorded as preparation failures and are not tested. All successfully prepared candidates form the confirmation family. Its membership and each candidate’s region, members, weights, basis, and reference direction are frozen before held-out fitting. Discovery-stage redundancy removal and the 200-candidate discovery budget remain in place. Held-out failures remain in this frozen family.

### Statistical tests of direction and amplitude

For each candidate, held-out evidence is evaluated for group alignment, group amplitude, and alignment of its individual members. The reporting rule combines BH-adjusted group evidence with a strict majority of BH-adjusted member tests, as defined below.

#### Held-out fits

Each member response *Y*_*ig*_ and the group response *Y*_*iG*_ are fitted separately on *S* ∩ *H* by model (15) with the same frozen basis *B*_*S*_. Each response has its own coefficients and covariance; sharing the basis does not pool member coefficients. The coefficient covariance is estimated by the HC3 sandwich estimator,

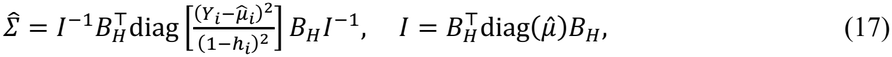

where *B*_*H*_ contains the rows of *B*_*S*_ on *S* ∩ *H*, 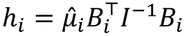 is the leverage of location *i*, and the residual degrees of freedom are *ν =* |*S* ∩ *H*| − *n*_*B*_. The fitted field over *R* is 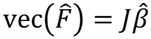, where 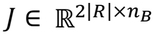 stacks the rows of *T*_*x,R,S*_*B*_*S*_ and *T*_*y,R,S*_*B*_*S*_. For the group, this estimates the gradient of log∑_*g*∈*G*_*w*_*g*_*λ*_*ig*_, where *λ*_*ig*_ *= µ*_*ig*_/*E*_*i*_ is the exposure-adjusted rate of member *g*. Inference assumes that *B*_*S*_ represents the member and group log-rate surfaces and that held-out errors are independent across locations.

#### Test statistics

Let *v =* 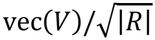, which has unit length, and 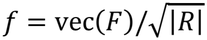, with estimate 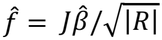 and covariance 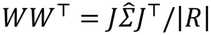. Direction and amplitude are measured by the whole-field cosine and the mean signed projection,

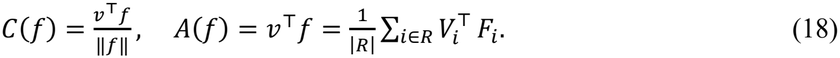

The null hypotheses are *C*(*f*_*G*_) ≤ *c*_0_ for the group direction and *A*(*f*_*G*_) ≤ *δ* for the amplitude. Each member has a separate direction null *C*(*f*_*g*_) ≤ *c*_0_. The reporting rule requires at least *k =* ⌊*m*/2⌋ + 1 significant member tests among the *m =* |*G*| frozen members, where *c*_0_ *=* 0.*7* and *δ =* 0.0255 log rate per 100 µm.

#### Direction test This test asks whether the field of the group, or of a member, lies inside the cone

{*f*:*C*(*f*) > *c*_0_} around *v*. The cone is an intersection of half-spaces, so its complement, the null hypothesis, is a union of one-sided linear hypotheses *a*^Τ^*f* ≤ 0. Each is tested by a one-sided *t* test with *ν* degrees of freedom, and all are rejected at level *α* exactly when the whole ellipsoid 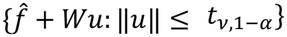 lies inside the cone. Requiring all rejections is an intersection-union test at level *α*, and the *P* value is the smallest such level,

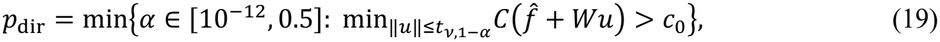

found by bisection, with the inner minimum computed globally; 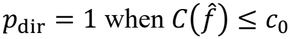.

#### Amplitude test

This test asks whether the mean projection of the group field exceeds *δ*. The statistic 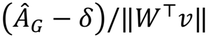, with 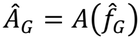, is referred to a *t* distribution with *ν* degrees of freedom,

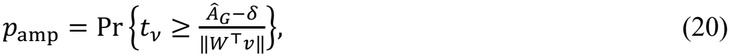

bounded below by 10^−12^. Members are not tested for amplitude.

#### Member agreement

The member direction *P* values are adjusted by BH within the complete frozen gene group. An unavailable member retains *p*_*g*_ *=* 1 and remains in the denominator *m*. With the values ordered as *p*_(1)_ ≤ ⋯ ≤ *p*_(*m*)_, their adjusted values are

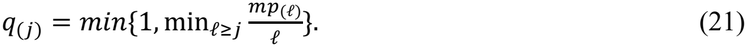

The adjusted values are mapped back to their original members. Member agreement passes when at least *k* of the *m* values are at most 0.05.

#### Group P value and reporting

The direction and amplitude tests of the group are combined by an intersection-union maximum,

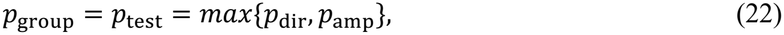

with *p*_group_ *=* 1 when the group fit is unavailable or *S* ∩ *H* has fewer than 20 locations. BH is applied to the group P values over the entire frozen family, including held-out failures and candidates that fail member agreement. A candidate triplet is reported only when its held-out group inference is valid, its group-adjusted value *q*_group_ is at most 0.05, and its member-agreement rule passes.

#### Error control

BH adjustment controls the false discovery rate of the group tests across the frozen family, and member tests are adjusted within each gene group. Reported triplets are a subset of the significant group tests, but the combined rule with the member majority is not calibrated as a test of the complete triplet; we therefore assessed the error rate of complete reports empirically on null and difficult-null slices (Fig. 2h). P values of the descriptive readouts in the applications are not adjusted for spatial autocorrelation.

### Generation of simulated data

We used simulated spatial transcriptomic slices with known ground truth to evaluate how well GeneField recovers spatial gene programs and how often it makes reports that the true expression fields do not support. A spatial gene program is the type of event that GeneField is designed to detect: a group of genes whose expression changes in a common direction across a contiguous region. Each planted program *j* is therefore defined by a core region *R*_*j*_, a gene group *G*_*j*_, and a direction field 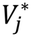. We used the human dorsolateral prefrontal cortex Visium sample 151673 [3] as the reference for our simulated slices. The reference supplied realistic spot coordinates and sequencing depths, together with the gene identifiers, whereas all expression rates and programs were generated from explicit models. The main steps of the generation include: (1) constructing the slice layout from a local neighborhood of reference spots; (2) assigning a spatially constant background expression rate to every gene; (3) planting three spatial gene programs with linear, radial, and curved gradient fields; and (4) sampling counts from the resulting expected counts. We also generated two types of null slices without programs: matched flat nulls, and difficult nulls that contain spatially structured measurement perturbations.

### Slice layout

#### Reference data

The reference sample contains 3,639 spots. All simulated slices use the same random subset of 800 genes, drawn once with a fixed seed from the 3,000 most frequently detected genes of the reference, each of which is detected in at least 10% of spots.

#### Spatial templates

Each slice was built from a local template of 800 reference spots, chosen using coordinates alone. For each of the 200 spots closest to the coordinate-wise median of the reference, we took its 800 nearest spots as a candidate template and discarded duplicate candidates. The 100 spots of a template closest to its centroid form its core. A template was eligible if every core spot lay at least 810 µm inside the convex hull of the template; this margin covers the program support, which extends up to 600 µm beyond the core (equation (27)), plus the 210 µm radius of the gradient operator of GeneField. Each design replicate (see “Simulation factors and replicates”) used one eligible template drawn uniformly at random.

#### Slice layout

The selected template was copied into three blocks, each rotated by an independent random angle, and the blocks were placed side by side with a horizontal gap of 500 µm, giving 2,400 spots per slice. Each block contains one 100-spot core and, in positive slices, one program. Every spot retains the library size *L*_*i*_ of its reference spot, and its exposure is

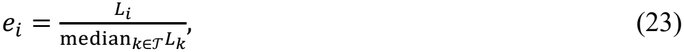

where *J* is the selected template. These exposures were used to generate the counts and were stored with the data. The full-panel analysis described below used observed library totals as offsets instead.

### Background expression

We first assigned a spatially constant expression rate to every gene. Let *Y*_*ig*_ be the count of gene *g* at spot *i* and *µ*_*ig*_ its expected count. For each gene, we drew *h*_*g*_ ∼ Uniform(1,1.2) and set

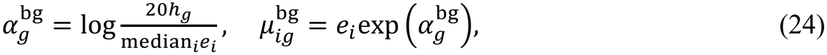

so that the expected background count at the median exposure lies between 20 and 24. Expected counts therefore vary between spots only through *e*_*i*_. The background log rates 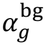 are fixed within a design replicate and are kept by all genes that are not program members. Apart from the library sizes, no reference expression values were used; in particular, no cell-type effects, gene-gene correlations, or spatially correlated background components were added.

### Spatial gene programs

Next, we planted one program in each block of a positive slice: a linear field in block 1, a radial field in block 2, and a curved field in block 3. A program is specified by its gene group, a potential function whose gradient gives the direction of change, a spatial support that confines the change to the neighborhood of its core, and a gradient strength.

#### Gene groups

A random permutation of the 800 genes, fixed within a design replicate, assigns an ordered pool of 50 genes to each program, giving 150 distinct genes. For group size *m*, the gene group *G*_*j*_ consists of the first *m* genes of pool *j*; groups of different sizes are therefore nested.

#### Potential functions

Let *x*_*i*_ be the coordinates of spot *i* in micrometers, *o*_*j*_ the centroid of the core *R*_*j*_ and 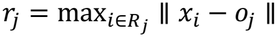 the core radius. With a random angle ω_*j*_ ∼ Uniform(0,2π), *u*_*j*_ = (cosω_*j*_ , sinω_*j*_)^T^ and *v*_*j*_ = (−sinω_*j*_ , cosω_*j*_)^T^, the potentials of the three shapes are

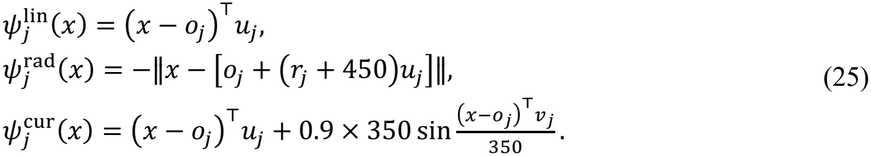

The radial potential increases toward a source at distance *r*_*j*_ + 450 µm from *o*_*j*_ along *u*_*j*_, so that its directions converge across the core, and the sinusoidal bend of the curved potential turns the direction away from *u*_*j*_ by up to arctan0.9 ≈ 42°. Each potential was centered on its core and divided by the median norm of its analytic gradient over the core,

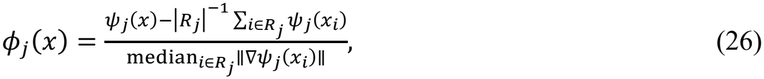

so that the three shapes have the same median gradient norm of 1 over the core and one strength parameter gives comparable gradients. The true direction field of program *j* is the unit analytic gradient 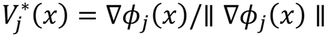

#### Spatial support

Let *d*_*ij*_ be the distance in micrometers from spot *i* to the nearest core spot of program *j*. The support weight

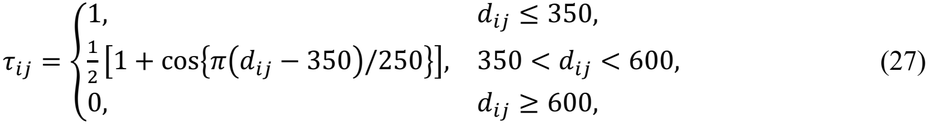

keeps the full field within 350 µm of the core and returns it smoothly to the background rate between 350 and 600 µm. The support *S*_*j*_ = {*i*: *τ*_*ij*_ > 0} lies entirely within block *j*, so the supports of the three programs are disjoint. We call *S*_*j*_ \ *R*_*j*_ the band of program *j*.

#### Expected counts

For every member *g* ∈ *G*_*j*_, the log rate is a program intercept plus a spatial offset common to all members,

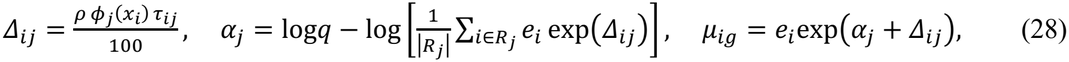

where *ρ* is the gradient strength and *q* the expression level. Because *ϕ*_*j*_ has a median gradient norm of 1 over the core, where *τ*_*ij*_ = 1, *ρ* is the median norm of the analytic log-rate gradient over the core, per 100 µm. The intercept *α*_*j*_ sets the mean expected count of each member over the core to exactly *q*, so that *q* and *ρ* control the expression level and the gradient separately; no minimum expected count was imposed. All members of a program have identical expected counts at every spot, which do not depend on the group size, and the background heterogeneity *h*_*g*_ affects only non-member genes. Applied to the true log rates, the finite-bandwidth gradient operator of GeneField (radius 210 µm, bandwidth 150 µm) gives gradients that differ slightly from the analytic ones, by different amounts for the three shapes; these operator gradients were stored for diagnosis, and *ρ* was not rescaled to match them.

#### Count sampling

Finally, counts were drawn independently across spots and genes from one of three distributions,

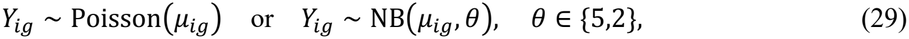

where NB(µ, θ) is the negative binomial distribution with mean µ and variance µ + µ^2^/θ; θ = 2 gives stronger overdispersion than θ = 5. The three noise settings share the same expected counts for a given design replicate, expression level, group size, and gradient strength, and each slice has its own count seed. Zeros were retained, and no truncation, zero inflation, or additional dropout was applied. Positive slices and matched flat nulls contain no spatially correlated technical noise.

### Null slices

#### Matched flat nulls

Each matched flat null uses the template, layout, exposures, gene pools, and background rates of the positive slices of the same design replicate, but contains no program. For the first *m* genes of each pool *j*, we removed the spatial offset and recalibrated a constant intercept so that the core mean is again *q*:

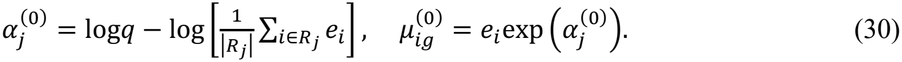

These genes thus have the core mean of their positive counterparts but a rate that is constant over the whole slice; the match concerns the core mean only, not the pointwise profile or the slice total. The 3*m* calibrated genes are recorded separately and are not true events. Counts were drawn as in equation (29).

### Difficult nulls

In difficult nulls, all biological rates are spatially constant, but counts are generated through a measurement layer with shared technical capture fields, a smooth error in the recorded exposure, and spatially varying ambient RNA, which can create coherent gradients of non-biological origin. One fixed design was realized 12 times with different random seeds. Each realization uses the reference sample, the 800 genes, and the three-block layout described above, and no program, group size, or expression level is imposed.

### Biological rates

Let *L*_med_ be the median library size over all reference spots and *η*_*g*_ the logarithm of the total reference count of gene *g* divided by the total library size. The biological expected count is

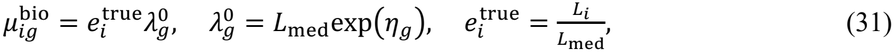

where, unlike in equation (23), the exposure is normalized by the median over all reference spots, the scale on which *η*_*g*_ was estimated. Gene-specific negative binomial sizes θ_*g*_ were estimated from the reference by the method of moments (median 6.6 across the 800 genes).

#### Technical capture fields

In each block, we drew four Gaussian-process fields *Z*_1_, *…* , *Z*_4_ with squared-exponential kernels of length scales 150, 150, 450, and 450 µm and standardized each to zero mean and unit variance within the block. Each gene has a loading vector *β*_*g*_ ∈ *ℝ*^4^ of unit length, obtained by normalizing a vector whose first entry was drawn from Un*iform*(0.25,1) and whose other entries were drawn from *N*(0,1). The first field therefore shifts all genes in the same direction, whereas the other three induce gene-specific positive and negative responses. The loadings are shared by the three blocks, whereas the fields are drawn independently for each block. The amplitude of the technical effect of each gene is anchored to 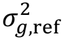, the spatially structured residual variance of the gene in the reference on the *log*(1 + 10^4^*Y*/*L*) scale, estimated as the partial sill of an exponential variogram after removal of layer means and shared smooth factors. To convert this variance to the log-rate scale, we used the sensitivity of the transformed expression to the log rate,

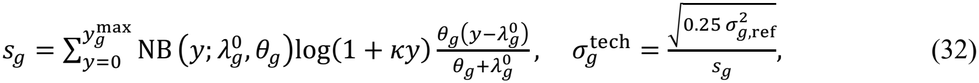

where NB(*y;* λ, θ) is the negative binomial probability mass with mean λ and size θ, *κ* = 10^4^/*L*_med_, and 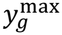 is the 1 − 10^−10^ quantile of the distribution, with a minimum of 50. Because θ_*g*_ (*y* − λ)/(θ_*g*_ + λ) is the derivative of the log probability with respect to *log*λ, *s*_*g*_ is the derivative of *E*{*log*(1 + *κY*)} with respect to the log rate. The factor 0.25 is a fixed stress level rather than an estimate of the purely technical fraction of 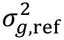, which can also contain unmodeled biological structure. Within each block, the combined field of each gene was standardized, scaled to 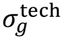 and shifted so that the exposure-weighted total expected count of the gene in the block is unchanged:

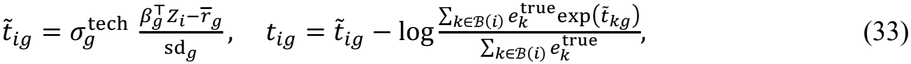

where *Z*_*i*_ = (*Z*_1_ (*x*_*i*_), *…* , *Z*_4_ (*x*_*i*_))^T^,*ℬ*(*i*) is the block that contains spot *i*, and 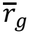 and sd_*g*_ are the mean and standard deviation of 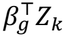 over that block. The technical effects therefore redistribute the expected counts of each gene within a block without changing its block total.

#### Exposure error and ambient RNA

The generator also records an exposure with a smooth log error, 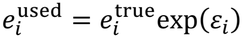, where *ε*_*i*_ is a Gaussian-process field with length scale 300 µm, scaled to a standard deviation of 0.10 in each block. This error does not change the biological expected count and affects an analysis only when the recorded exposure is used as its offset; the library-total analysis below does not use it. Ambient RNA follows a fixed expression spectrum 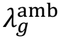, estimated from the white-matter spots of the reference with a half-count added to each gene total and to the library total, and rescaled to the same summed abundance as λ^0^. The ambient fraction at spot *i* is *f*_*i*_ = 0.1 *expit*(*ξ*_*i*_ + *b*_*f*_), where *ξ*_*i*_ is a block-standardized Gaussian-process field with length scale 450 µm and the intercept *b*_*f*_ makes the mean of *f*_*i*_ over the slice exactly 0.05; every fraction is below 0.1.

#### Counts

The measured expected counts and the observed counts are

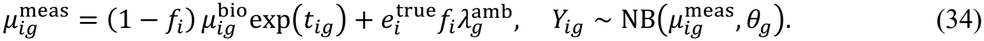

Counts are independent given µ^*mea*s^ but dependent marginally through the shared fields; no further noise, dropout, or clipping was added. Counts, coordinates, and the recorded exposure are saved. Biological rates and their full-panel proportions are spatially constant, so every report on a difficult null is a biological false report. Measured expression proportions can nevertheless contain coherent gradients of technical origin, which counts alone do not in general distinguish from biological ones. The measured expected counts and recorded-exposure log rates were stored separately for diagnosis.

### Simulation settings

#### Simulation scenarios

Using the generation procedure above, we designed three scenarios to evaluate the recovery of planted programs and the false reports of GeneField.

#### Scenario 1: positive slices

Each slice contains three programs, with linear, radial, and curved fields. This scenario evaluates how well GeneField recovers planted programs under different expression levels, group sizes, gradient strengths, shapes, and count noise.

#### Scenario 2: matched flat nulls

Slices are generated as in Scenario 1, but the would-be member genes have spatially constant rates calibrated to the same core mean. This scenario evaluates false reports caused by independent count noise, at the same expression levels and for the same genes as in Scenario 1.

#### Scenario 3: difficult nulls

Biological rates are spatially constant, but the measurements contain spatially correlated technical capture effects, exposure errors, and ambient RNA. This scenario evaluates whether spatially structured measurement artifacts lead GeneField to report biological programs.

### Simulation factors and replicates

In Scenario 1, we varied five factors: the expression level *q* (with values {2,5,10} counts per spot), the group size *m* (with values {10,30,50} genes), the gradient strength *ρ* (with values {0.0*6*,0.12,0.24} per 100 µm), the gradient shape (linear, radial, and curved), and the count noise (Poisson, and negative binomial with θ ∈ {5,2}). Because every positive slice contains all three shapes, the other four factors define 3^4^ = *8*1 conditions. In Scenario 2, gradient strength and shape do not exist, and expression level, calibrated set size, and count noise define 27 conditions. Scenario 3 uses a single fixed design.

Each condition of Scenarios 1 and 2 was simulated in three design replicates. A design replicate fixes the spatial template, block layout, program directions, gene pools, and background rates; conditions with the same replicate index share these elements and differ only in their factor levels and count draws, which allows paired comparisons between conditions. Scenario 3 was realized 12 times. In total, we generated 336 slices: 243 positive slices containing 729 planted programs, 81 matched flat nulls, and 12 difficult nulls. Each of the 243 combinations of the five factors is thus represented by three programs. Every slice has its own count seed, and the same template can be selected by different design replicates or realizations. Because paired conditions share their design and the three blocks of a slice copy one template, slices of paired conditions and the three programs within a slice are related observations rather than independent biological replicates. All settings and random seeds were fixed before the counts were generated and are listed in the simulation specification file; no slice or condition was replaced or excluded on the basis of detection results.

#### Application of GeneField

Each of the 336 slices was analyzed separately with the original discovery procedure, all discovery-prepared candidates, and the member-BH strict-majority reporting rule. The offset at each location was its observed total count over all 800 input genes (total=None, library_total); the stored generator exposures were not used. The discovery and held-out split, cosine threshold 0.7, amplitude threshold 0.0255 per 100 µm, shared member basis, and BH levels 0.05 were fixed. Gene names and ground truth were not used by the algorithm.

#### Comparative evaluation

The comparison included GeneField, LSGI, SLOPER, GASTON, and GASTON-Mix on the same 336 slices. Comparator outputs were converted to regions, gene groups, and direction fields using fixed method-specific adapters and output presets. The metrics below therefore evaluate each method together with its adapter, rather than assuming that all methods natively report the same statistical object. Ground truth was used only for evaluation.

### Evaluation metrics

A final report consists of a region *R*, a gene group *G* with weights *w*_*g*_ and a direction field *V* over the spots *i* ∈ *R*. For GeneField, the unit of evaluation is the reported triplet before any merging. We evaluated recovery of planted programs and support from the complete true biological field separately. Recall measures recovery of the planted design targets; the primary precision measures the fraction of final reports supported by the true field. These endpoints use different definitions of a successful report.

#### Matching to planted programs

For a planted program *j* and a report, we computed the region Jaccard index and the gene-member F1 score,

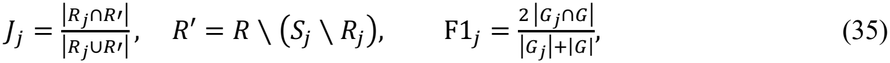

where the reported spots in the band *S*_*j*_ \ *R*_*j*_ are removed from *R*. This primary regional criterion targets the core and ignores reported spots in that program*’*s band. Two sensitivity criteria were retained: strict-core matching targets the core and counts all reported spots outside it in the union, whereas complete-support matching targets the full support *S*_*j*_ and ignores no band spots. Each criterion defines a different regional recovery target.

At each shared core spot *i* ∈ *R*_*j*_ *∩ R′*, direction agreement between unit-normalized vectors is the signed cosine 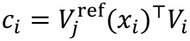. The reference direction is obtained by applying the finite gradient operator to the log of the mean full-panel biological proportion of the true members and normalizing the resulting vectors; it can differ from the analytic direction used to generate the program. A report is compatible with a planted program if *J*_*j*_ *≥* 0.3, *F*1_*j*_ *≥* 0.5, both directions are defined at every shared core spot, and the median signed cosine is at least 0.7. Reports were assigned to programs one to one, maximizing first the number of compatible matches and then the sum of *J*_*j*_*F*1_*j*_ over matched pairs. The same procedure uses the full support as the target in the complete-support sensitivity analysis.

#### Recall

Gene-set recall, regional recall, and joint-event recall were computed independently. For gene-set and regional evaluation, exactly identical, nonempty predicted sets were deduplicated; true sets were deduplicated in the same way. Gene sets were matched using member F1 at least 0.5, and regions using Jaccard index at least 0.3. Each assignment maximized first the number of compatible matches and then the sum of the relevant F1 or Jaccard scores. Joint matching used all final reports and the combined criteria above. For endpoint *k* on slice *s*, let *M*_*s*,*k*_ be the number of one-to-one matches and *T*_*s*,*k*_ the number of true targets. We defined *Recall*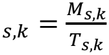. Each positive slice has three true targets for each endpoint. A positive slice with no predictions has recall zero; recall is undefined on null slices. A true target can contribute at most one match, so additional compatible reports do not increase recall.

#### Related design metrics

The supplementary design-target assessment uses precision 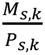 and design-detection 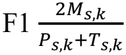, where *P*_*s*,*k*_ is the number of unique predicted gene sets, unique predicted regions, or final joint reports, respectively. Design precision is undefined with no predictions. Design-detection F1 is zero for a positive slice with no predictions and undefined without true targets. It is not formed by combining true-field precision with design recall. Mean target member F1 and mean target Jaccard are separate overlap-quality summaries: each uses a maximum-total-score assignment without a compatibility threshold and assigns zero to unmatched true targets.

#### Directional error

Direction error was evaluated only for jointly matched reports. At each shared target spot, the signed angular error is 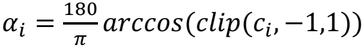, in degrees from 0 to 180; opposite directions are not treated as equivalent. We first averaged these angles across shared spots within a matched event, then averaged the event means within its slice, and finally averaged across positive slices with at least one joint match, giving equal weight to each valid slice. The primary analysis uses the shared core spots; complete-support sensitivity uses shared support spots. Event medians were retained as a supplementary summary. A slice with no joint match has undefined direction error, not zero. This conditional error describes directions among successfully recovered events and must be interpreted together with joint recall, the number of joint matches, and the number of valid slices.

#### Biological support

Independently of matching, every report was checked against the complete biological field for its own region, gene group, direction field, and weights. Nonzero reported direction vectors were normalized to unit length, with zero vectors retained as zero. For this library-total analysis, let λ_*ig*_ be the biological expected count of gene g at spot i divided by the total biological expected count of all 800 input genes at that spot. In positive and matched-flat slices, the biological expected counts equal the generated expected counts. Measured proportions were computed separately from the measured expected counts using their own full-panel sums. Using the gradient operator of GeneField (radius 210 µm, bandwidth 150 µm), we computed the group field *F*^*G*^ as the gradient of *log ∑*_*g*∈*G*_ *w*_*g*_ λ_*ig*_, and the member fields *F*^*g*^ as the gradients of *log*λ_*ig*_. These truth fields reflect the input-panel normalization; the generator expression level and analytic gradient strength retain their definitions in equation (28). For a field *F* on *R*, the whole-field cosine with *V* and the mean signed projection on *V* are

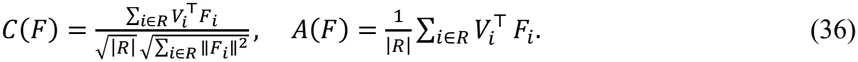

For a field whose root-mean-square magnitude is at most 10^−15^, its whole-field cosine is defined as zero. A report is biologically supported at amplitude *δ* if the gradient operator is valid at every reported spot, *C*(*F*^*G*^) > 0.*7*, *A*(*F*^*G*^) > *δ* per 100 µm, and *C*(*F*^*g*^) > 0.*7* for at least ⌊|*G*|/2⌋ + 1 members. Reported gene weights were normalized to sum to one; adapters without gene weights used uniform weights. These direction, amplitude, and member-agreement properties were evaluated on the true field independently of statistical significance or design matching. The primary criterion uses *δ* = 0.0255, the amplitude threshold used by GeneField. A separate diagnostic applies *δ* = 0.051 to the same reports. An additional diagnostic for GeneField evaluated the same criteria against measured proportions to distinguish lack of biological support from lack of support even in the measurement field.

#### Precision and false-positive counts

For slice *s*, let *N*_*s*_ be the number of final reports and *S*_*s*_(*δ*) the number supported by the biological field at threshold *δ*. The false-positive count is *U*_*s*_ (*δ*) = *N*_*s*_ − *S*_*s*_(*δ*), and true-field precision is *Precision*_*s*_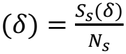, defined only when *N*_*s*_ > 0. Each final report is counted once, including duplicate or overlapping reports; this is a report count, not the number of genes, spots, or distinct biological events. With no reports, the false-positive count is zero and precision is undefined. Because biological fields are constant on both null scenarios, all their reports are biological false positives, even when some are supported by a technical measurement field.

#### False discovery proportions

For each slice and each support threshold, the false discovery proportion is

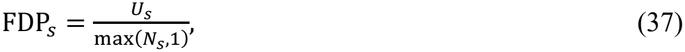

where *N*_*s*_ and *U*_*s*_ denote the report and false-positive counts at that threshold, respectively. Thus *FDP*_*s*_ = 0 when no reports are made. We report the total false-positive count, the mean count per slice, the mean FDP over all slices, the fraction of slices with at least one false positive, and the pooled false-positive fraction *∑*_*s*_ *U*_*s*_ / *∑*_*s*_ *N*_*s*_. The pooled fraction is undefined if the total number of reports is zero. For slices with reports, true-field precision equals one minus FDP. However, mean precision excludes slices without reports whereas mean FDP includes them, so the two overall means are not generally complementary.

#### Aggregation and graphical display

The summary unit was a simulated slice. Metrics were first calculated per slice and then summarized as the unweighted mean and sample standard deviation over the applicable slices, with the valid-slice count reported for each metric. The sample standard deviation uses denominator *n* − 1 and is undefined for one valid slice. All positive slices contribute to recall, including slices with zero detections; precision requires at least one report, and direction error requires at least one joint match. Pooled ratios were labeled separately and were not substituted for slice means. Positive slices, 81 matched flat nulls, and 12 difficult nulls were summarized separately.

Overall positive summaries contain 243 slices per method; each level of a single varied factor contains 81 before metric-specific exclusions. Each complete factorial setting contains three design replicates. Marginal summaries pool the levels of other factors, so their standard deviations reflect variation across those conditions as well as count and design variation. In the recall, precision, and direction panels, displayed intervals are the mean plus or minus one half of the sample standard deviation; they are neither standard errors nor confidence intervals. The null false-positive panel instead shows the distribution of per-slice counts, including zeros: boxes span the first to third quartiles with a median line, whiskers extend to the most extreme observations within 1.5 interquartile ranges, and a separate diamond marks the mean. Undefined metrics remain missing rather than being set to zero or one.

#### Interpretation

With three design replicates per condition and 12 difficult-null realizations, condition-specific error rates have limited precision, and some slices of the panel were inspected during method development.

### Analysis of the head and neck squamous cell carcinoma dataset

#### Data and runs

Integer counts, spot coordinates, and tissue images of 24 Visium sections, one per patient, were obtained from GEO (GSE268014), and the spot annotations, program scores, extended program gene lists, and single-cell annotations of the 10 patients with matched single-cell data from the authors’ repositories [32]. The 77,604 spots retained by the authors’ quality control were analyzed. GeneField was run on each section with all genes, the total UMI count of each spot as exposure, array coordinates converted to micrometers (100 µm between neighboring spots), split seed 1729, and the default settings (direction cosine threshold 0.7, minimum amplitude 0.0255 log rate per 100 µm, BH adjustment at 0.05 for group and member tests, and a strict majority of members). The discovery stage reached the cap of 200 candidates in three sections.

#### Fields and pairs

After confirmation, we grouped reported triplets within each section by complete linkage (region Jaccard index at least 0.4, at least half of the genes of the smaller group shared, mean signed direction cosine at least 0.7). Each group defines one gene field, even when it contains a single triplet. The statistical tests apply to the constituent triplets. The field spans the union of their regions and includes genes that passed the member test in at least one triplet. Its local direction at each spot is the normalized mean of the direction vectors of the triplets covering that spot. Two fields were paired if they shared at least 30 spots, and classified as co-directional or opposing if their mean signed direction cosine was above 0.5 or below −0.5. For each pair, the Spearman correlation between the coordinate of the first field and the UMI share of the genes specific to the second field was computed on shared held-out spots.

#### Program annotation

The genes of each triplet were compared with each of the 16 extended program gene lists of the original study by hypergeometric tests, with the gene panel of the section as background and BH adjustment over the 16 programs; a triplet was assigned to the program with the smallest q value if q < 0.05, and a field to the most frequent program of its triplets. Programs were grouped as differentiation (senescence program), basal and pEMT epithelial (epithelial and pEMT programs), other epithelial (secretory and hypoxia programs), stromal and immune (fibroblast, complement, macrophage, and T-cell programs), and unassigned.

#### Zones and boundary normal

Spots in zones 1-3 were treated as epithelial and spots labeled Non_Epithelial as non-epithelial; other spots did not define the boundary. A signed depth was the distance from an epithelial spot to the nearest non-epithelial spot, and minus the distance from a non-epithelial spot to the nearest epithelial spot. Its gradient was estimated at each spot by a least-squares plane over spots within 210 µm (at least seven) and normalized, giving a unit normal pointing into the nest. The cosine between the direction field and this normal was averaged over the supported spots of a field and compared with the cosine obtained when the direction field was replaced by its normalized mean. The zone held-out check used the Spearman correlation between the field coordinate and the UMI share of the field genes on held-out spots of the zone with most held-out spots of the region (at least 20).

#### Marker profiles

For each field, we reconstructed a scalar field coordinate from the local direction vectors by least squares. We ranked held-out spots by this coordinate and divided them into four equal-frequency bins. Expression in a bin was the sum of the UMIs of a gene or marker set divided by all UMIs of the bin; fold changes compare the highest with the lowest bin. Profiles were computed on all held-out spots of the region or, for readouts inside the nest, on held-out spots in zones 1-3 (at least 40). Marker sets were fixed: differentiation (*SPRR1B, SPRR2A, SPRR3, IVL, KRT13, CNFN*), basal (*KRT5, KRT14, KRT15, TP63*), pEMT (*LAMC2, LAMB3, LAMA3, PDPN, MMP10, PTHLH, TNC*), matrix (*COL1A1, COL1A2*, COL3A1, *DCN, LUM*), and plasma cell (*JCHAIN, MZB1, IGKC, IGHG1*); sets with fewer than 100 UMIs were not assessed. The shares of non-epithelial, zone 1, and zone 2-3 spots were computed in quartiles of the field coordinate on held-out spots.

#### Deconvolution

RCTD (v2.0.0, full mode) [50] was run on raw counts with the authors’ single-cell labels at two resolutions: broad cell types, and cancer-cell states, in which states with at least 25 reference cells were modeled separately. Ten sections used the patient’s own single-cell data and 14 used pooled cells of other patients with the same site and HPV status (at most 500 cells per label and donor). In nine patients, a fit that excluded the patient’s own cells gave the same top cell type for 73% of regions. The Spearman correlation between the field coordinate and the normalized weights was computed on held-out epithelial spots.

### Analysis of the gastric cancer dataset

#### Data and runs

We obtained the count matrices, spot positions, and tissue images of 72 Visium sections from GEO (GSE270678) and the spot-level annotation and single-cell objects from the authors’ repository [36]. The 33 primary sections of 19 patients were analyzed; spots with more than 500 UMIs and more than 200 detected genes were kept, which reproduced the 61,035 spots of the original study. The annotated regions are the four spatial regions that the original study assigned to these spots (NCR, ICR, SMSR, and LAR), and the expression clusters are its per-section clusters (10-21 per section); neither was used by GeneField. Each section was analyzed independently with the default settings of GeneField (direction cosine above 0.7, mean projection above 0.0255 log rate per 100 µm, strict majority of members), from raw counts of all genes. Within each section, we merged reported triplets into gene fields using the rule described for the head and neck dataset. For field-level statistics, we used the constituent triplet with the largest region to represent each field.

#### Field coordinate and readouts

For each reported triplet, we reconstructed a scalar field coordinate by least-squares integration of local direction vectors over edges between neighboring spots in the largest connected component. We profiled expression on the held-out spots used for confirmation. The overall increase in group expression on these spots therefore provides no independent test of the triplet. Within-region and within-cluster profiles, cell-type estimates, and expression of other genes depend less directly on confirmation. We evaluated prediction separately in withheld tiles (see “Prediction in withheld tiles”). The expression of a gene set was summarized as its share of the UMIs of a spot and related to the field coordinate by Spearman correlation. An annotated region was counted for a field when it contained at least 10% of the spots of the field. The within-region and within-cluster correlations were computed on the held-out spots of the annotated region, or of the expression cluster, that contained the most spots of the field, when at least 20 such spots were available. Fields with at least 20 such spots are called testable. The fraction of spots in an annotated region was computed in quartiles of the field coordinate for each triplet and summarized by the median over the triplets of a patient. For the comparison of NCR with ICR, only the held-out spots in these two regions were used, quartiles were formed among them, and triplets needed at least 20 such spots with both regions present. For cancer-cell fields, the correlation between the UMI share of the gene group and the field coordinate was also computed separately on the held-out spots in ICR and on those in NCR, when each region contained at least 20 such spots.

#### Pairs of fields

For pairs of fields sharing at least 30 spots, pairs with a mean cosine between the two direction fields of at least 0.5 or at most −0.5 on the shared spots were called co-directional or opposing. The genes specific to one field of a pair were its genes that were absent from the gene group of the other field; their UMI share was related to the coordinate of the other field on the shared held-out spots, for both orders of the pair.

#### Source cell type

Cell-type composition was estimated with RCTD in full mode, using a reference of 18 cell types built from the single-cell data of the same cohort. The source cell type of a field was the cell type with the highest mean specificity of the genes of the field, where the specificity of a gene is its reference expression in a cell type divided by its sum over the 18 types. Fields were grouped as epithelial (cancer cells and other gastric epithelium), stromal (fibroblast, contractile mesenchyme, endothelial, and Schwann cells), or immune. Markers outside the gene group were the 20 most specific reference genes of the source cell type that were not in the gene group, excluding mitochondrial and ribosomal genes. The local gradient of a cell-type weight was fitted at each held-out spot by a plane through the weights of the held-out spots within three spot spacings, and compared with the direction at that spot by the cosine, averaged over the field. Cancer-cell, contractile, and fibroblast fields are those with the cancer cell, contractile mesenchyme, or the fibroblast as source cell type. B-cell fields are those assigned to naive and memory B cells or to germinal-center B cells; the 27 triplets assigned to naive and memory B cells consisted mainly of ribosomal protein genes, which are most specific to lymphocytes in the reference.

#### Prediction in withheld tiles

In each of the 33 sections, we divided the array into tiles of 2 × 2 spots using spatial coordinates alone. We withheld about 25% of the tiles (15,320 spots) from the entire GeneField run. GeneField split the remaining 45,715 spots into discovery and held-out confirmation sets. With default settings, this run yielded 120 reported triplets. Of these, 118 had at least 12 pairs of neighboring spots in withheld tiles (22 sections, 15 patients). We evaluated these triplets directly, without matching them to the 245 triplets from the full dataset. For each neighboring pair in the withheld tiles, we interpolated the local direction from the nearest training spots in the region. Projecting that direction onto the vector between the spots predicted the sign and relative size of the difference in gene-group expression. We measured group expression as the mean across member genes after standardizing each gene on the training spots. The signed agreement is the cosine between predicted and observed differences over the pairs of a triplet (0, no prediction; 1, proportional). It was summarized by the median over the triplets of a section and the mean over the sections of a patient, and tested over patients by a two-sided sign-flip test. Controls used the same pairs of withheld spots. Gene controls replaced the gene group by sets of other genes of the same size. Each member gene was matched to one of the 25 genes nearest to it in three properties computed on the training spots: log mean expression, logit detection rate, and the correlation of expression between neighboring spots, each scaled by its standard deviation across genes. Candidates were genes outside the group that were detected in at least 0.2% of the training spots, and no gene was used twice in a set. Thirty-two such sets were scored with the region and direction field of the triplet, and their median was compared with the score of the gene group. Spatial controls moved the region and direction field by 500 or 800 µm in each of the six directions of the array. A shift was used when it had at least 12 pairs, at least half as many as the original region, and shared at most 25% of its pairs with the original region, and the median over the usable shifts was compared when at least two were available (83 triplets). The rotation control turned the direction field by 90° at every spot. The global plane was a single plane fitted by least squares to the gene group over all training spots of the section. The local plane was fitted separately for each pair to the gene group on the up to 24 nearest training spots within 350 µm of the midpoint of the pair (at least six), with Gaussian weights of standard deviation 150 µm. For both planes, the gradient served as the predicted direction.

#### Marker sets

Marker sets outside the gene groups of the example fields were fixed: epithelial (*EPCAM, KRT8, KRT18, KRT19, CLDN4, ELF3*), enterocyte (*CDH17, FABP1, FABP2, KRT20, GPA33*), and cancer-associated fibroblast (*FAP, COL8A1, THBS2, CTHRC1*). Fold changes along a field compare the highest with the lowest quartile of the field coordinate on held-out spots.

#### Tissue image

The analysis of the tissue image is described in the Supplementary Methods.

### Analysis of the hepatocellular carcinoma dataset

#### Data

Raw counts, spot coordinates, response labels, and spot cluster annotations of seven Visium sections were obtained from GEO (GSE238264) and the original study [38].

#### Fields and pairs

We merged reported triplets into fields and paired fields according to the rules used for the head and neck dataset. Held-out checks used the Spearman correlation between the field coordinate and the UMI share of the relevant genes on held-out spots. Moran’s I was computed for all genes of a section.

#### Marker profiles and screens

Field coordinates and quartile profiles were computed as for the head and neck dataset. Marker sets were fixed across sections: MHC class II (*CD74, HLA-DRA, HLA-DRB1, HLA-DPA1, CIITA*), matrix (*COL1A2, DCN, LUM, FAP*), T cell (*CD3D, CD3E, TRAC, CD8A, CD2*), hepatocyte (*ALB, APOA1, TTR, ASGR1, CYP2E1*), B cell (*MS4A1, CD79A, CD79B, CD37, CD22*), plasma cell (*JCHAIN, MZB1, SDC1, TNFRSF17*), and antioxidant (*NQO1, TXNRD1, GCLC, GCLM, HMOX1, AKR1B10*). For the AFP-SPINK1 screen, fields with at least 100 UMIs of each gene were assessed and counted as antiparallel if one gene changed at least 1.25-fold and the other at most 0.8-fold. The immune-rich and immune-poor outlines of HCC1R were digitized from the original study. Marker sets with fewer than 100 UMIs on the held-out spots of a field are not reported.

#### Independent cohort

Raw counts of Visium CytAssist samples from 11 patients with HCC sampled before and after immunotherapy, the CODEX cell positions and cell types of co-registered fields of view, and the spot coordinates transformed to the CODEX images were obtained from Zenodo (10.5281/zenodo.15392699) [40]. GeneField was run with unchanged settings on 19 samples: nine pre-treatment biopsies (308-1,064 spots), two post-treatment sections analyzed whole (3,089 and 3,427 spots) and, to limit memory use, eight 3 mm square windows from seven further post-treatment sections (975-1,067 spots), centered on a CODEX field of view where one existed and on the median spot coordinate otherwise. Two pre-treatment biopsies and the post-treatment sections of two patients were not analyzed. The screening rule and marker sets were applied unchanged, except that the probe set contains no HLA genes, so that the MHC class II set was CD74 and CIITA. For the protein comparison, cells within 27.5 µm of a spot center were assigned to the spot, and the fractions of T cells (CD4 and CD8), fibroblasts, and epithelial cells were compared between the low and the high half of the field coordinate, read in the direction of increasing MHC class II and matrix markers, for fields with at least 30 spots inside a field of view; the direction of change was taken from the sign of the Spearman correlation between the cell fraction and the field coordinate. HLA-DR protein intensity was also examined and was not consistently related to the field coordinate (positive in 21 of 38 fields).

#### Enrichment

The genes of each field were tested against Reactome and the MSigDB Hallmark and KEGG collections by hypergeometric tests with BH adjustment, with the genes detected in the discovery spots of the section as background.

### Comparison with other methods on the tumor datasets

#### Methods and runs

LSGI, GASTON, and GASTON-Mix were run at the source commits and with the settings of the simulation benchmark, on the raw counts and coordinates of the spots that passed quality control in the analyses above, on one CPU thread and without tuning on these data. GeneField was run with its default settings in every dataset, and its reported triplets were merged into fields with the rule used for the head and neck dataset. A run that failed or exceeded 12 h or 64 GB was recorded as without output and was not repeated with other settings. SLOPER was not run because a single section took 7-19 h on a graphics processor. Comparators were run in Python 3.12 with NumPy 2.3; for GASTON-Mix, one alias removed in NumPy 2 was restored without other changes.

#### Correspondence

Comparator outputs were converted to regions, gene groups, and directions with the frozen adapters of the simulation benchmark, and we treated each gene field obtained after merging GeneField triplets as one report. Two reports of different methods in the same section corresponded when they shared at least 30 spots and at least three genes or half of the smaller gene group. For each corresponding pair, we computed the Jaccard indices of the gene groups and of the regions and the mean cosine between the two directions on the shared spots.

#### Information

For each section we counted the reports, the fraction of spots covered by at least one report, and the distinct genes, and for each report its spots, its genes, and the circular dispersion of its directions, one minus the length of the mean unit vector. For the coordinate permutation, the coordinates of the spots that passed quality control were randomly reassigned once in 23 sections (the seven hepatocellular carcinoma discovery sections and eight head and neck and eight gastric sections drawn with seed 1729 before any run), and every method was run again on the whole section.

#### Known structures

Eight structures were defined from the annotations of the original studies before the comparators were run: the nest-stroma border, squamous differentiation, and lymphoid aggregates of the head and neck sections; smooth muscle and stroma, the lymphocyte aggregated region, and the cancer-stroma border of the gastric sections; the immune-rich and immune-poor outlines of HCC1R and the whole sections of the four responders for the regression bed. Lymphoid aggregates of the head and neck sections were the non-epithelial spots in the top 5% of the mean expression of *CCL19, CCL21, MS4A1*, and *CD79A*. A method had an output on a structure when one of its reports shared at least 30 spots with the structure and, where marker genes were defined, contained at least one of them (Supplementary Table 1).

#### Side-by-side views

Fig. 6g shows the tissue around the gene fields whose groups contained marker genes of the structure, selected by rules fixed before the runs: fields with squamous differentiation or fibroblast genes in P5751 and fields with lymphoid genes in D18T2. The protocol specified four further places, which are not shown. For the D18T2 field, the reference direction was the gradient of the signed distance to the boundary of the annotated lymphocyte aggregated patch that the field overlaps (positive inside the patch), estimated as for the nest boundary of the head and neck sections. The direction of a method at a spot was counted as pointing toward the aggregate when its cosine with this reference was positive.

## Data availability

No new experimental data were generated in this study, and all analyzed datasets are publicly available. The Visium data of head and neck squamous cell carcinoma [32], gastric cancer [36], and hepatocellular carcinoma [38] are available from GEO under accession numbers GSE268014, GSE270678, and GSE238264, respectively. The Visium CytAssist and CODEX data of the independent hepatocellular carcinoma cohort [40] are available from Zenodo (https://doi.org/10.5281/zenodo.15392699). The dorsolateral prefrontal cortex sample 151673 used as the reference for the simulations [3] is available through the spatialLIBD project (http://research.libd.org/spatialLIBD/). Spot and single-cell annotations were obtained from the repositories of the original studies [32, 36, 38]. Gene sets were obtained from Reactome (https://reactome.org) and MSigDB (https://www.gsea-msigdb.org).

## Code availability

GeneField is implemented in Python and is freely available at https://github.com/ZijieJin/GeneField.

## Acknowledgement

AI tool (GPT 6.2 Astra) was used for language improvement. The prompt was: “Please improve the language of my manuscript. The language should be accurate, professional, and concise.”

## References

1. Halpern, K.B., et al., Single-cell spatial reconstruction reveals global division of labour in the mammalian liver. Nature, 2017. 542(7641): p. 352–356.

2. Rogers, K.W. and A.F. Schier, Morphogen gradients: from generation to interpretation. Annual Review of Cell and Developmental Biology, 2011. 27: p. 377–407.

3. Maynard, K.R., et al., Transcriptome-scale spatial gene expression in the human dorsolateral prefrontal cortex. Nature Neuroscience, 2021. 24(3): p. 425–436.

4. Liu, Y., et al., Identification of a tumour immune barrier in the HCC microenvironment that determines the efficacy of immunotherapy. Journal of Hepatology, 2023. 78(4): p. 770–782.

5. Ståhl, P.L., et al., Visualization and analysis of gene expression in tissue sections by spatial transcriptomics. Science, 2016. 353(6294): p. 78–82.

6. Rao, A., et al., Exploring tissue architecture using spatial transcriptomics. Nature, 2021. 596(7871): p. 211–220.

7. Moses, L. and L. Pachter, Museum of spatial transcriptomics. Nature Methods, 2022. 19(5): p. 534–546.

8. Svensson, V., S.A. Teichmann, and O. Stegle, SpatialDE: identification of spatially variable genes. Nature Methods, 2018. 15(5): p. 343–346.

9. Sun, S., J. Zhu, and X. Zhou, Statistical analysis of spatial expression patterns for spatially resolved transcriptomic studies. Nature Methods, 2020. 17(2): p. 193–200.

10. Zhu, J., S. Sun, and X. Zhou, SPARK-X: non-parametric modeling enables scalable and robust detection of spatial expression patterns for large spatial transcriptomic studies. Genome Biology, 2021. 22(1): p. 184.

11. Edsgärd, D., P. Johnsson, and R. Sandberg, Identification of spatial expression trends in single-cell gene expression data. Nature Methods, 2018. 15(5): p. 339–342.

12. Weber, L.M., et al., nnSVG for the scalable identification of spatially variable genes using nearest-neighbor Gaussian processes. Nature Communications, 2023. 14(1): p. 4059.

13. Miller, B.F., et al., Characterizing spatial gene expression heterogeneity in spatially resolved single-cell transcriptomic data with nonuniform cellular densities. Genome Research, 2021. 31(10): p. 1843–1855.

14. DeTomaso, D. and N. Yosef, Hotspot identifies informative gene modules across modalities of single-cell genomics. Cell Systems, 2021. 12(5): p. 446–456.e9.

15. Chen, C., H.J. Kim, and P. Yang, Evaluating spatially variable gene detection methods for spatial transcriptomics data. Genome Biology, 2024. 25(1): p. 18.

16. Zhao, E., et al., Spatial transcriptomics at subspot resolution with BayesSpace. Nature Biotechnology, 2021. 39(11): p. 1375–1384.

17. Hu, J., et al., SpaGCN: Integrating gene expression, spatial location and histology to identify spatial domains and spatially variable genes by graph convolutional network. Nature Methods, 2021. 18(11): p. 1342–1351.

18. Dong, K. and S. Zhang, Deciphering spatial domains from spatially resolved transcriptomics with an adaptive graph attention auto-encoder. Nature Communications, 2022. 13(1): p. 1739.

19. Long, Y., et al., Spatially informed clustering, integration, and deconvolution of spatial transcriptomics with GraphST. Nature Communications, 2023. 14(1): p. 1155.

20. Singhal, V., et al., BANKSY unifies cell typing and tissue domain segmentation for scalable spatial omics data analysis. Nature Genetics, 2024. 56(3): p. 431–441.

21. Townes, F.W. and B.E. Engelhardt, Nonnegative spatial factorization applied to spatial genomics. Nature Methods, 2023. 20(2): p. 229–238.

22. Velten, B., et al., Identifying temporal and spatial patterns of variation from multimodal data using MEFISTO. Nature Methods, 2022. 19(2): p. 179–186.

23. Tang, J., et al., The interpretable multimodal dimension reduction framework SpaHDmap enhances resolution in spatial transcriptomics. Nature Cell Biology, 2026. 28(2): p. 363–377.

24. Ma, C., et al., Belayer: Modeling discrete and continuous spatial variation in gene expression from spatially resolved transcriptomics. Cell Systems, 2022. 13(10): p. 786–797.e13.

25. Chitra, U., et al., Mapping the topography of spatial gene expression with interpretable deep learning. Nature Methods, 2025. 22(2): p. 298–309.

26. Chitra, U., et al., GASTON-Mix: a unified model of spatial gradients and domains using spatial mixture-of-experts. Bioinformatics, 2025. 41(Supplement_1): p. i523–i532.

27. Liang, Q., et al., LSGI: interpretable spatial gradient analysis for spatial transcriptomics data. Genome Biology, 2025. 26(1): p. 238.

28. Wang, A., et al. Mapping spatial gradients in spatial transcriptomics data with score matching. bioRxiv, 2025. DOI: 10.1101/2025.11.24.690257.

29. MacKinnon, J.G. and H. White, Some heteroskedasticity-consistent covariance matrix estimators with improved finite sample properties. Journal of Econometrics, 1985. 29(3): p. 305–325.

30. Berger, R.L., Multiparameter Hypothesis Testing and Acceptance Sampling. Technometrics, 1982. 24(4): p. 295–300.

31. Benjamini, Y. and Y. Hochberg, Controlling the False Discovery Rate: A Practical and Powerful Approach to Multiple Testing. Journal of the Royal Statistical Society Series B: Statistical Methodology, 1995. 57(1): p. 289–300.

32. Simkin, D., et al., Spatial analysis of head and neck cancer identifies two ecosystems with distinct modes of epithelial-to-mesenchymal transition. Nature Genetics, 2026. 58(9): p. 2240–2253.

33. Chernock, R.D., Morphologic Features of Conventional Squamous Cell Carcinoma of the Oropharynx: ‘Keratinizing’ and ‘Nonkeratinizing’ Histologic Types as the Basis for a Consistent Classification System. Head and Neck Pathology, 2012. 6(S1): p. 41–47.

34. Bill, R., et al., CXCL9:SPP1 macrophage polarity identifies a network of cellular programs that control human cancers. Science, 2023. 381(6657): p. 515–524.

35. Puram, S.V., et al., Single-Cell Transcriptomic Analysis of Primary and Metastatic Tumor Ecosystems in Head and Neck Cancer. Cell, 2017. 171(7): p. 1611–1624.e24.

36. Gao, S., et al., A spatially resolved atlas of gastric cancer characterises a lymphocyte-aggregated region. Nature Communications, 2026. 17(1): p. 2059.

37. Ho, W.J., et al., Neoadjuvant cabozantinib and nivolumab convert locally advanced hepatocellular carcinoma into resectable disease with enhanced antitumor immunity. Nature Cancer, 2021. 2(9): p. 891–903.

38. Zhang, S., et al., Spatial transcriptomics analysis of neoadjuvant cabozantinib and nivolumab in advanced hepatocellular carcinoma identifies independent mechanisms of resistance and recurrence. Genome Medicine, 2023. 15(1): p. 72.

39. Cottrell, T.R., et al., Pathologic features of response to neoadjuvant anti-PD-1 in resected non-small-cell lung carcinoma: a proposal for quantitative immune-related pathologic response criteria (irPRC). Annals of Oncology, 2018. 29(8): p. 1853–1860.

40. Wu, Z., et al. Spatial multi-omics and deep learning reveal fingerprints of immunotherapy response and resistance in hepatocellular carcinoma. bioRxiv, 2025. DOI: 10.1101/2025.06.11.656869.

41. Schumacher, T.N. and D.S. Thommen, Tertiary lymphoid structures in cancer. Science, 2022. 375(6576): p. eabf9419.

42. Shu, D.H., et al., Immunotherapy response induces divergent tertiary lymphoid structure morphologies in hepatocellular carcinoma. Nature Immunology, 2024. 25(11): p. 2110–2123.

43. Rojo de la Vega, M., E. Chapman, and D.D. Zhang, NRF2 and the Hallmarks of Cancer. Cancer Cell, 2018. 34(1): p. 21–43.

44. Yang, C., et al., SPINK1 Overexpression Correlates with Hepatocellular Carcinoma Treatment Resistance Revealed by Single Cell RNA-Sequencing and Spatial Transcriptomics. Biomolecules, 2024. 14(3): p. 265.

45. Gao, J., et al., Single-cell RNA sequencing reveals cell subpopulations in the tumor microenvironment contributing to hepatocellular carcinoma. Frontiers in Cell and Developmental Biology, 2023. 11: p. 1194199.

46. Man, K.-F., et al., SPINK1-induced tumor plasticity provides a therapeutic window for chemotherapy in hepatocellular carcinoma. Nature Communications, 2023. 14(1): p. 7863.

47. Hoshida, Y., et al., Integrative transcriptome analysis reveals common molecular subclasses of human hepatocellular carcinoma. Cancer Research, 2009. 69(18): p. 7385–7392.

48. Neufeld, A., et al., Inference after latent variable estimation for single-cell RNA sequencing data. Biostatistics, 2024. 25(1): p. 270–287.

49. Kleshchevnikov, V., et al., Cell2location maps fine-grained cell types in spatial transcriptomics. Nature Biotechnology, 2022. 40(5): p. 661–671.

50. Cable, D.M., et al., Robust decomposition of cell type mixtures in spatial transcriptomics. Nature Biotechnology, 2022. 40(4): p. 517–526.

51. Li, X., N. Zhang, and Z. Jin, SPADE: A Deep Learning Framework for Spatial Mapping and Quantitative Cell–Cell Interaction Inference. Advanced Science, 2026. 13(51): p. e76142.

