## Supplementary Figure for "GeneField discovers shared gene expression gradients with spatially varying directions"

[1]School of Mathematics and Statistics, Beijing Institute of Technology, Beijing, China
[2]Xuteli School, Beijing Institute of Technology, Beijing, China
[3]Department of Immunology, School of Basic Medical Sciences, Health Science Center, Peking University, Beijing, China
[4]Translational Cancer Research Center, Peking University First Hospital, Beijing, China
*Corresponding author. Email: zijiejin@bit.edu.cn
#These authors contributed equally to this work.


**This supplementary file includes:**

Supplementary Methods

Supplementary Figures 1 to 9

Supplementary Table 1

### Supplementary Methods

#### Tissue image of the gastric cancer sections

**Design.** The analysis of the tissue images was designed after the expression results of the gastric sections were available. The image measures, the neighborhoods, the marker panels with their expected directions, and the statistical tests were fixed before any image measure was extracted. The annotated regions of the original study were read only for the sensitivity analysis restricted to one region. Two further measures that do not depend on stain separation were added after the first extraction and are reported as post hoc (see below).

**Images and spots.** The high-resolution hematoxylin and eosin (H&E) images, spot positions, and scale factors of the 33 primary sections were obtained from GEO (GSE270678). For each of the 61,035 spots, the pixels within its 55 µm capture area were located with the full-resolution spot diameter and the scale factor of the section, which gave capture areas of 10.5 to 15.4 pixels in diameter. At this resolution nuclei cannot be counted, and the measures below describe staining rather than cell types. RGB intensities I were converted to optical densities, $-\ln((I + 1)/256)$, and pixels with a summed optical density below 0.3 were treated as background. A spot was evaluable when at least 12 of its pixels, and at least half of its capture area, were tissue, which held for 60,813 spots.

**Stain measures.** The optical densities of the tissue pixels were separated into hematoxylin, eosin, and DAB components with the fixed stain vectors of Ruifrok and Johnston [S1], and negative components were set to zero. The prespecified primary measure was the hematoxylin fraction, the summed hematoxylin component of a spot divided by its summed hematoxylin and eosin components. The prespecified secondary measure was the hematoxylin optical density, the summed hematoxylin component divided by the number of tissue pixels. With the fixed stain vectors, the eosin component was zero in many spots of strongly blue sections, so that the hematoxylin fraction reached its maximum of 1 in 17,245 of the 60,813 evaluable spots (28.4%). Because of this, and before their relation to the fields was examined, two measures computed directly from the pixel intensities were added as a post hoc sensitivity analysis, the optical density of the red channel minus that of the blue channel, which is higher in bluer tissue, and the mean optical density of the three channels.

**Gradients.** At every evaluable spot, the local gradient of each measure was estimated by least squares from the differences to the evaluable spots among its six array neighbors (100 µm), when at least three neighbors were available and the design had full rank (59,771 spots). In a sensitivity analysis, only neighbors in the same annotated region of the original study as the center spot were used (46,087 spots). Because the annotated regions were derived from expression, this analysis conditions on the expression-defined compartments.

**Direction relative to the stain.** For each of the 245 reported triplets, the cosine between the direction field and the unit gradient of a measure was computed at the held-out spots of the region at which the direction was supported and the gradient was defined, and averaged over these spots. Triplets with fewer than ten such spots were not evaluated. A negative mean cosine means that the measure decreases in the direction in which the gene group increases. Values were averaged over the triplets of a section and then over the sections of a patient, so that each patient contributed one value.

**Marker panels.** Triplets were assigned to eight marker panels fixed in advance when at least three genes of the panel passed the member test. The panels were B cell and lymphoid (MS4A1, CD79A, CD79B, CD19, CD22, CXCL13, FDCSP, CCL19, CCL21), collagen and matrix (COL1A1, COL1A2, COL3A1,

COL6A1, COL6A2, DCN, LUM), contractile (ACTA2, ACTG2, MYH11, TAGLN, DES, CNN1, MYL9), epithelial (EPCAM, KRT8, KRT18, KRT19, CLDN4, MUC1, CLDN7), gastric secretory (GKN1, GKN2, MUC5AC, MUC6, TFF1, TFF2, PGC, PGA3, PGA4, PGA5, LIPF, CLDN18), interferon and antigen presentation (IFIT1, IFIT2, IFIT3, MX1, ISG15, GBP1, STAT1, HLA-DRA, TAP1), intestinal epithelial (CDX2, VIL1, TFF3, MUC2, FABP1, GPA33, REG4, CEACAM5, CEACAM6, GUCY2C, KRT20, LGALS4, OLFM4, CDH17), and plasma cell (JCHAIN, MZB1, SDC1, XBP1, DERL3, TNFRSF17). Before the extraction, the B cell and lymphoid fields were expected to point toward stronger hematoxylin staining, and the collagen and contractile fields toward weaker staining. The other panels were examined without an expected direction.

**Statistics.** For each panel, measure, and neighborhood, the test statistic was the mean of the patient values. Its null distribution was obtained by rotating all direction vectors of a patient together by 0°, 90°, 180°, or 270°, independently between patients. These rotations keep the positions, the spatial structure of each field, and the correlation between neighboring directions. The two-sided P value was the fraction of rotation combinations with an absolute mean at least as large as the observed one, computed over all $4^n$ combinations for up to seven patients and from 99,999 random combinations, with one added to the numerator and the denominator, for more patients. Panels with fewer than three patients were only described. The P values of the 16 prespecified tests (eight panels and two measures) were adjusted by the Benjamini-Hochberg procedure separately for each neighborhood, with tests that could not be evaluated entered as $P = 1$, and the two post hoc measures were adjusted as a separate family.

**Control for a uniform bias.** As a descriptive control, the cosine expected after randomly permuting the direction vectors among the spots of a triplet was computed exactly as the scalar product of the mean direction and the mean unit gradient. It measures the part of the cosine that a uniform bias of the direction would produce without any correspondence between spots, and it is shown as gray dots in Supplementary Fig. 6. The rotation test was repeated after subtracting this expectation from each patient value.

#### Supplementary reference


S1. Ruifrok, A. C. & Johnston, D. A. Quantification of histochemical staining by color deconvolution. Anal. Quant. Cytol. Histol. 23, 291–299 (2001).

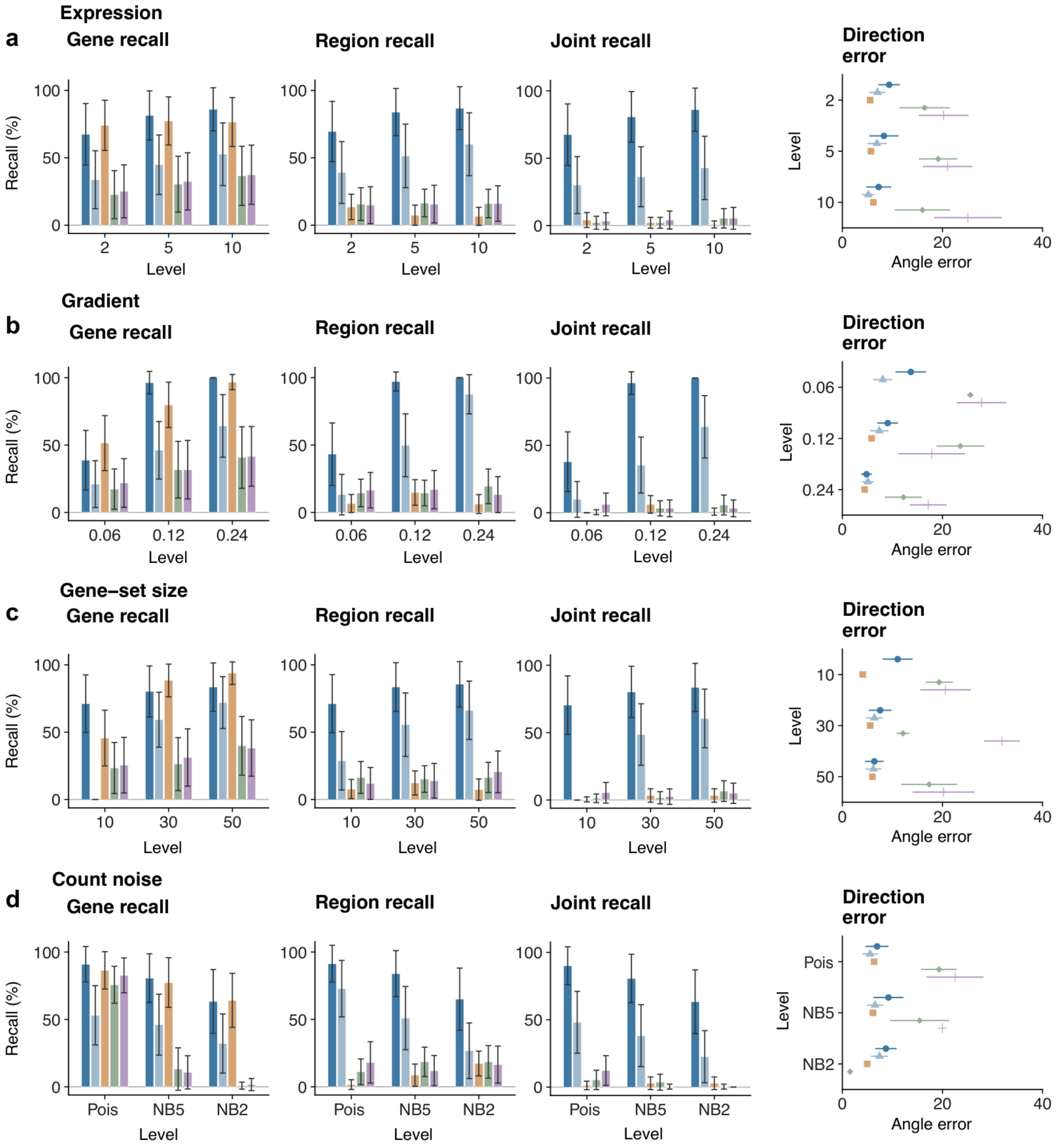


**Supplementary Figure 1: Recovery and direction error by simulation factor.** Gene-set, region, and joint recall and direction error of the five methods by mean expression (**a**), gradient strength (**b**), group size (**c**), and count noise (**d**). Colors of the methods as in Fig. 2.

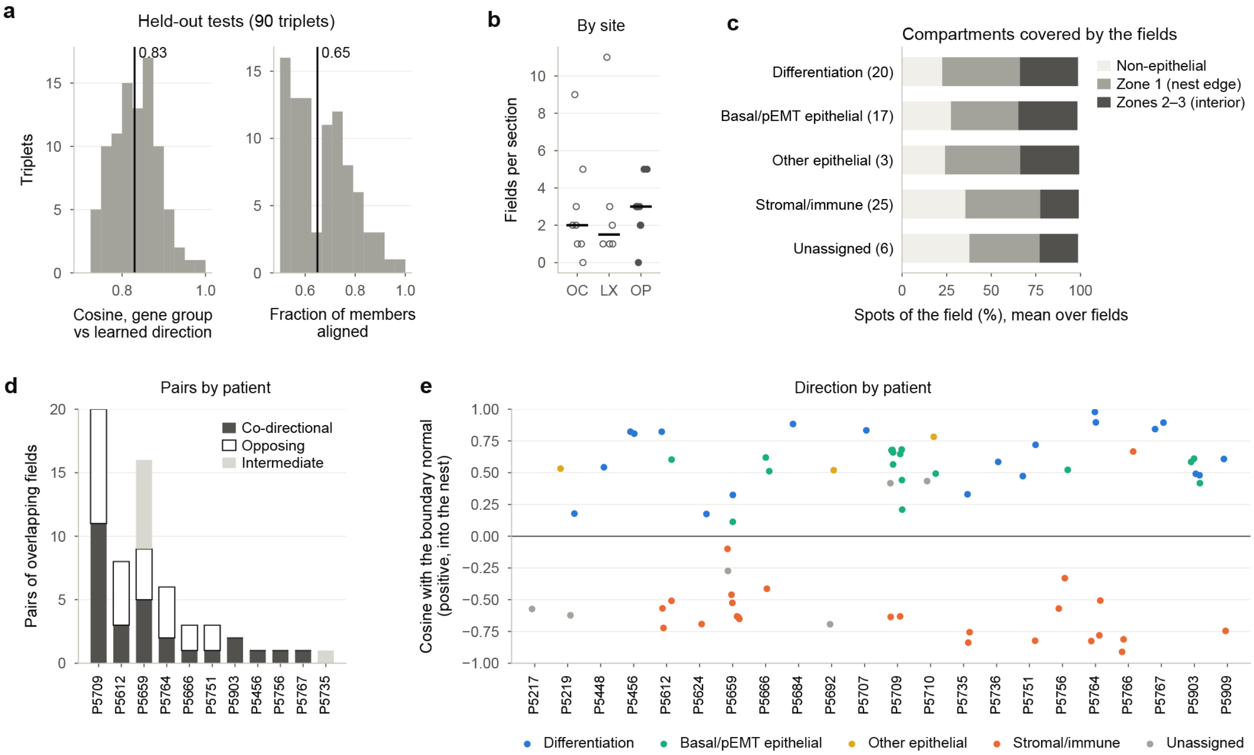


**Supplementary Figure 2: Triplets, compartments, and patient-level readouts in the head and neck cohort.** **a**, Held-out tests of the 90 reported triplets: cosine between the direction of the gene group and the learned direction, and fraction of members individually aligned with it; lines, medians. **b**, Number of fields per section by anatomical site; filled, HPV-positive; bars, medians. OC, oral cavity; LX, larynx; OP, oropharynx. **c**, Mean percentage of the spots of a field in each compartment of the original study, by the program group of the field (number of fields in parentheses). **d**, Number of pairs of overlapping fields by patient (62 pairs in 11 patients). **e**, Mean cosine between the direction field and the normal of the epithelial boundary for every field, by patient. The direction is as expected for 64 of the 65 assigned fields, and for all fields in 20 of 21 patients.

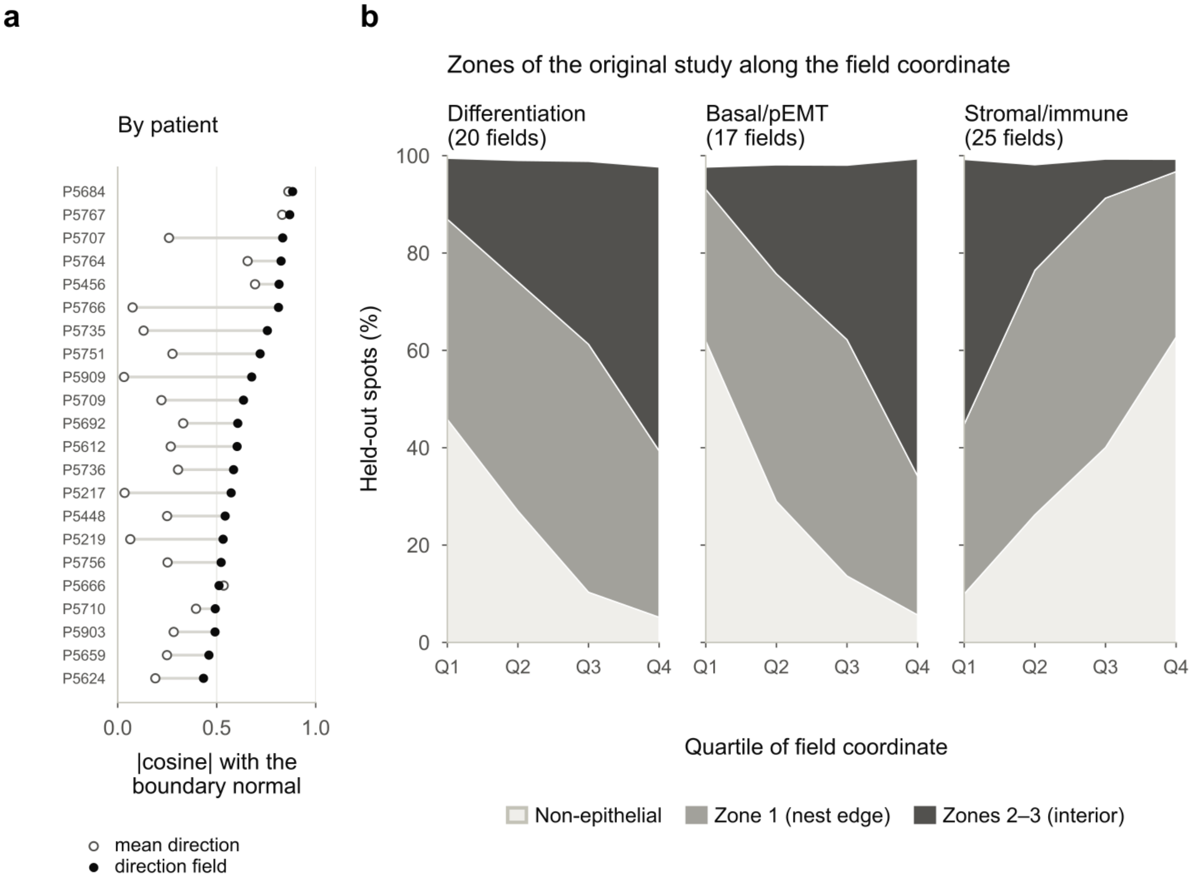


**Supplementary Figure 3: Zones along the fields and direction by patient in the head and neck cohort.** **a**, Median absolute cosine with the boundary normal over the fields of each patient, for the direction field and for its mean direction. **b**, Share of held-out spots in each compartment of the original study by quartile of the field coordinate, as the mean over the fields of a program group.

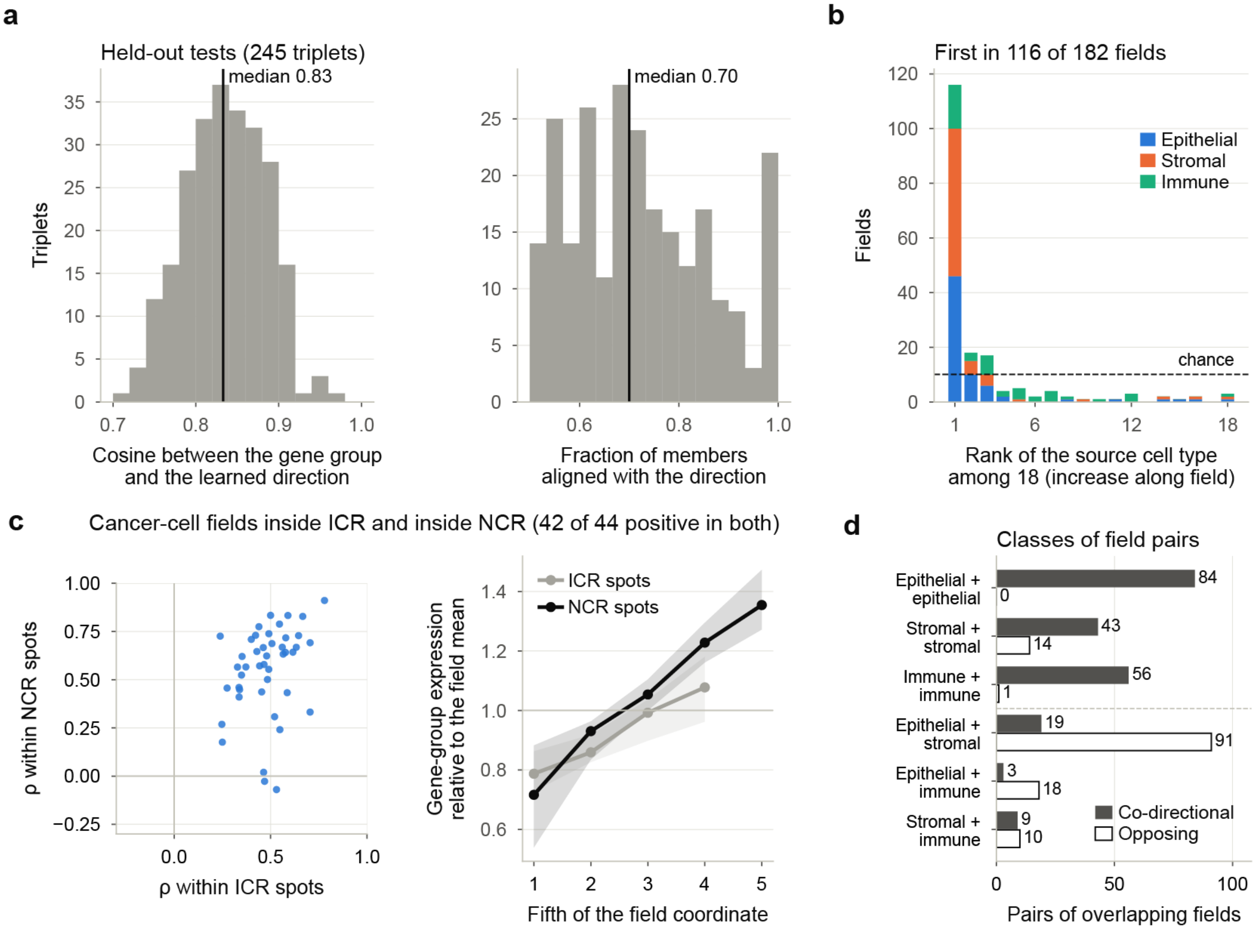


**Supplementary Figure 4: Properties of the gene fields in gastric cancer.** **a**, Held-out tests of the 245 reported triplets, as in Supplementary Fig. 2a. **b**, Rank of the source cell type of each field among the 18 cell types of the reference, ordered by the Spearman correlation of their RCTD weight with the field coordinate on held-out spots ($n = 182$ fields); dashed line, number expected by chance. The source cell type ranks first for 116 fields. **c**, Cancer-cell fields with at least 20 held-out spots in ICR and in NCR ($n = 44$ fields, 13 patients). Left, Spearman correlation ($\rho$) between the UMI share of the genes of the field and the field coordinate, within ICR spots and within NCR spots (positive in both for 42 fields). Right, expression of the gene group in fifths of the field coordinate, relative to the mean of the field (median and interquartile range over fields); fifths with fewer than ten fields are not shown. ICR, immunogenic cancer region; NCR, negative-immunogenic cancer region. **d**, Classes of the two fields in the 214 co-directional and 134 opposing pairs of Fig. 4g.

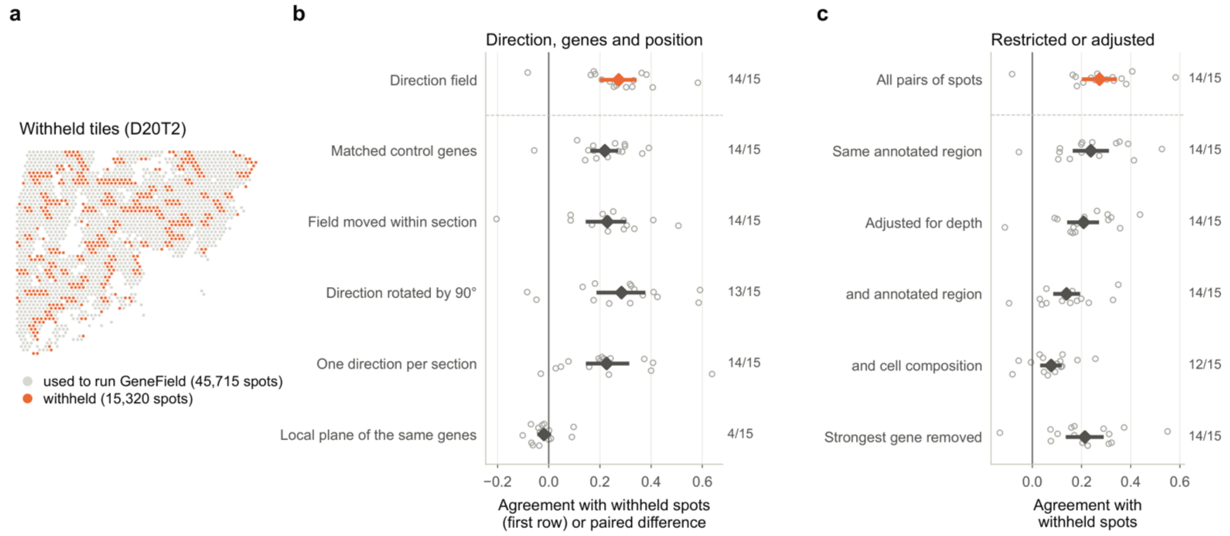


**Supplementary Figure 5: Prediction of expression differences in withheld tiles in gastric cancer.** **a**, Design, shown for D20T2: tiles of spots chosen from the array geometry alone were withheld, and GeneField was rerun on the remaining spots, which gave 120 reported triplets, 118 of them with enough withheld neighbors (22 sections, 15 patients). **b**, Signed agreement between the predicted and the observed difference of the gene group between neighboring spots in withheld tiles (first row), and paired difference between this agreement and that of five controls. **c**, The agreement for pairs of spots within one annotated region, after adjustment for sequencing depth, annotated region, and RCTD composition (added in turn), and after removal of the gene that contributed most. Circles, patients; diamonds, means over patients; bars, 95% bootstrap intervals over patients; numbers, patients with a positive value.

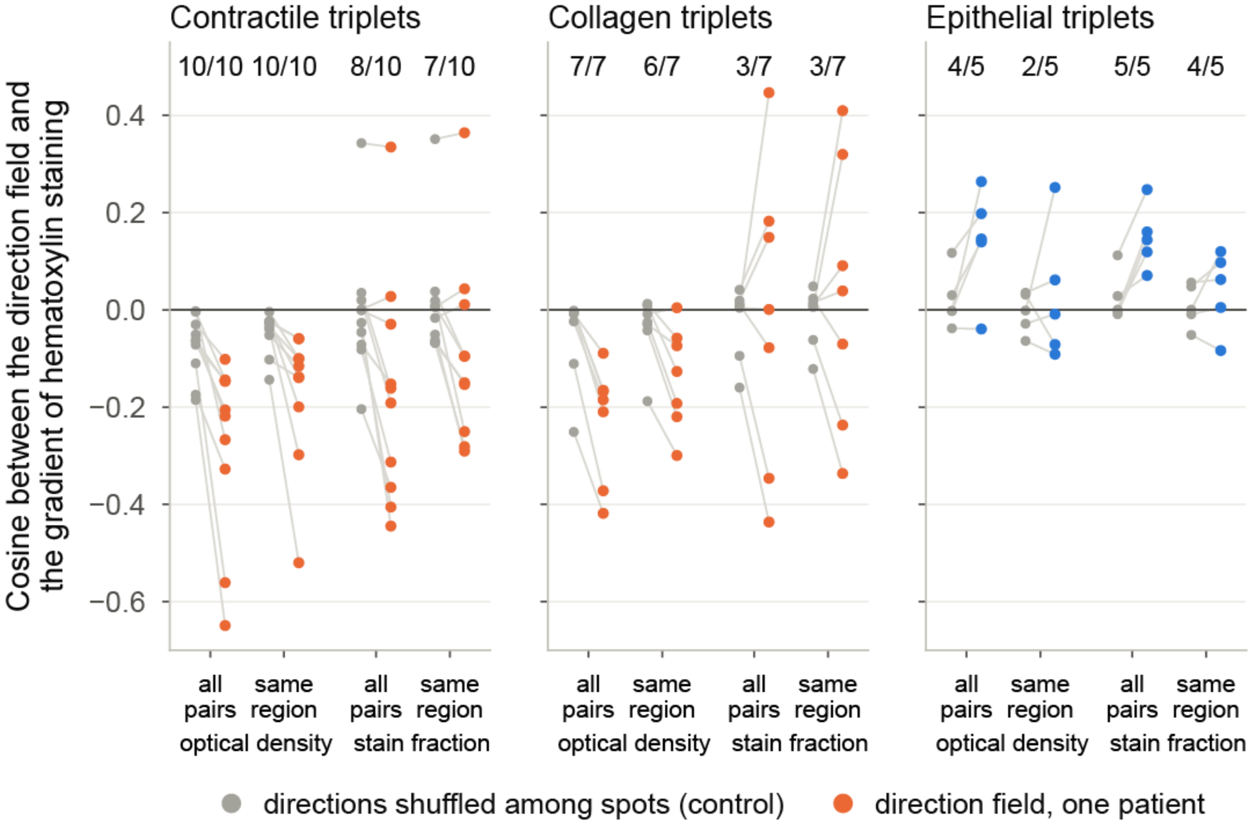


**Supplementary Figure 6: Tissue image in gastric cancer.** Cosine between the direction fields and the local gradient of hematoxylin staining in the tissue image, measured as optical density or as the fraction of the stain (the prespecified primary measure), over all pairs of neighboring spots or only pairs within one annotated region; dots, patients; numbers, patients with a decrease (contractile and collagen triplets) or an increase (epithelial triplets).

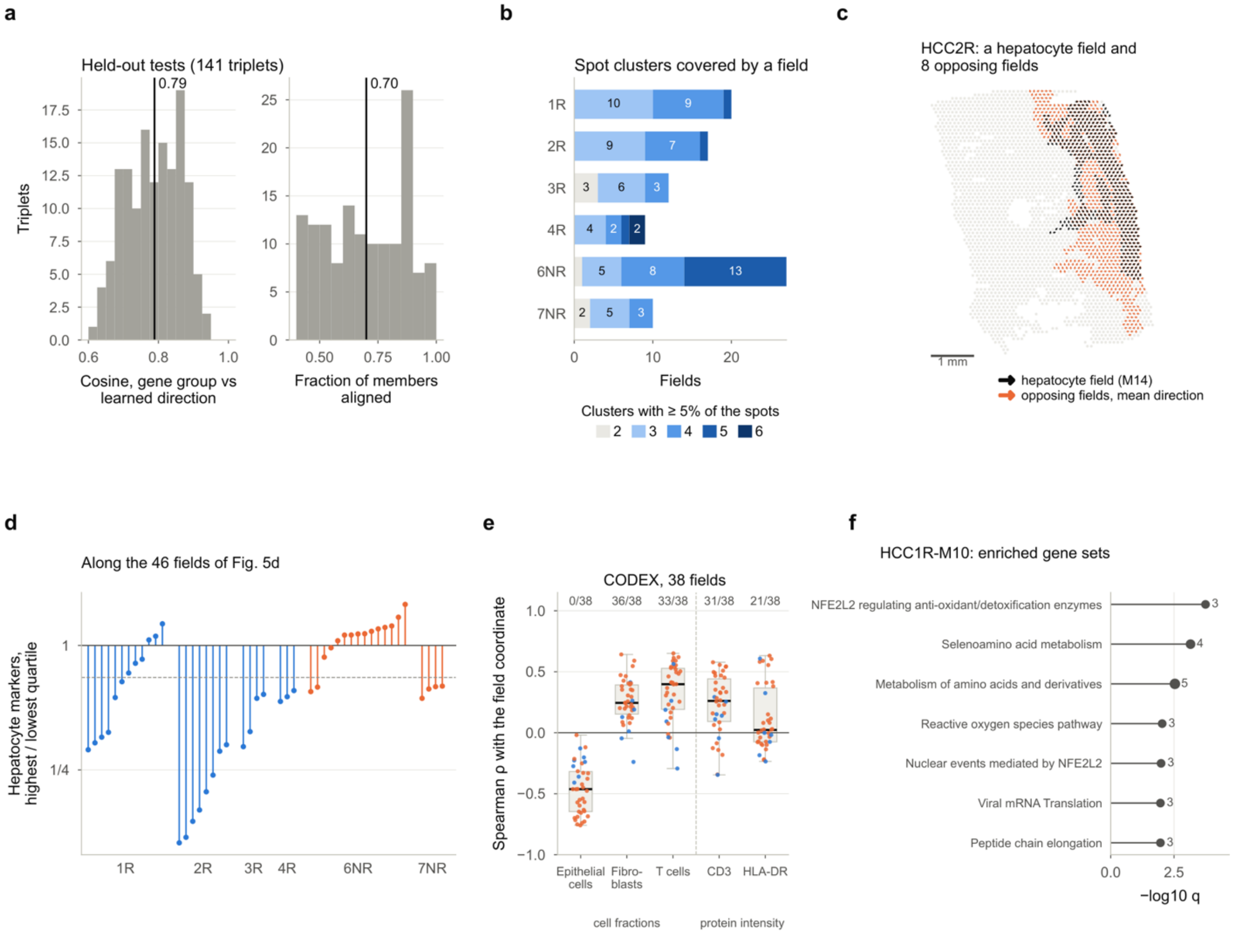



**Supplementary Figure 7: Triplets, fields, and readouts in the hepatocellular carcinoma cohorts.** **a**, Held-out tests of the 141 reported triplets, as in Supplementary Fig. 2a. **b**, Number of fields by the number of spot clusters of the original study that contain at least 5% of their spots, in each section. **c**, HCC2R: direction field of a hepatocyte field and mean direction of the eight fields that oppose it. **d**, Fold change of hepatocyte markers between the highest and the lowest quartile of the field coordinate along the 46 fields of Fig. 5d, read in the direction in which MHC class II markers increase; blue, responders; orange, non-responders; dashed line, 0.7 (below it, 21 of 27 fields in responders and 6 of 19 in non-responders). **e**, Independent cohort: Spearman correlation ($\rho$) between the field coordinate and the fraction of epithelial cells, fibroblasts, and T cells among the CODEX-imaged cells, and the CD3 and HLA-DR protein intensities, for the 38 fields of Fig. 5g; numbers, fields with $\rho > 0$. **f**, Gene sets enriched among the supported genes of HCC1R-M10; numbers, genes in the set.

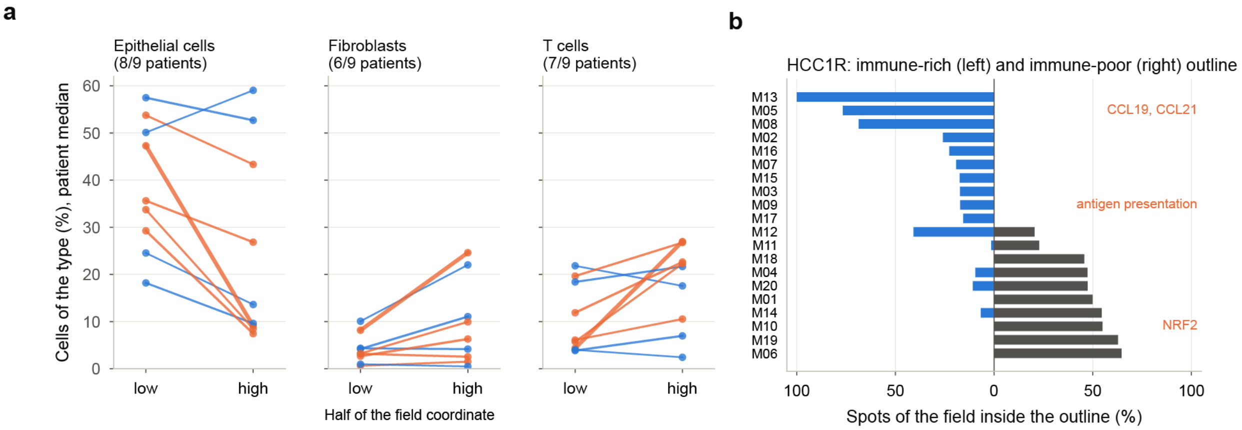


**Supplementary Figure 8: Annotated outlines and patient-level readouts in the hepatocellular carcinoma cohorts.** **a**, Independent cohort: percentage of epithelial cells, fibroblasts, and T cells among the CODEX-imaged cells in the low and the high half of the fields of Fig. 5g, as the median over the fields of each patient (38 fields, nine patients); blue, responders; orange, non-responders; in parentheses, patients with the change of Fig. 5g; line width, number of fields. **b**, HCC1R: percentage of the spots of each of the 20 fields inside the immune-rich and the immune-poor outline of the original study.

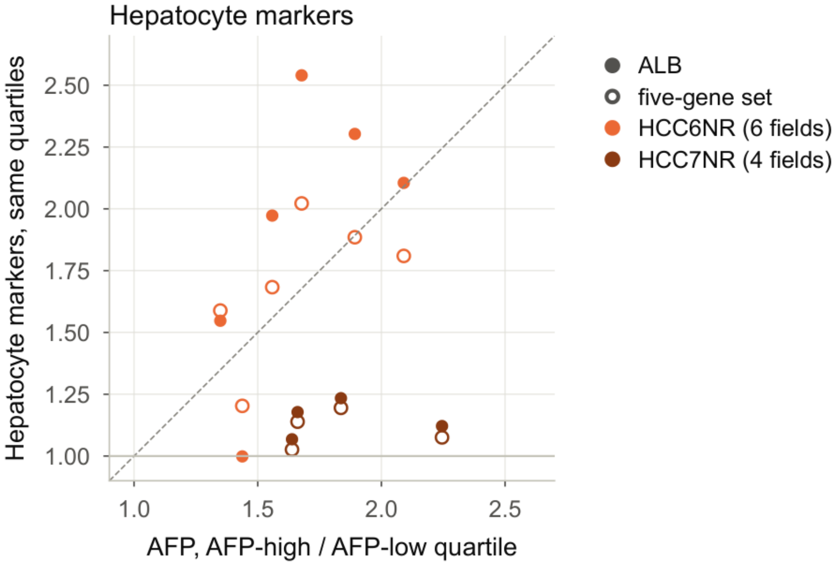


**Supplementary Figure 9: Hepatocyte markers along the *AFP* and *SPINK1* fields of HCC6NR and HCC7NR.** Fold change of *ALB* and of the hepatocyte marker set against that of *AFP*, between the lowest and the highest quartile of the field coordinate on held-out spots, for the ten fields along which *AFP* and *SPINK1* change in opposite directions (Methods), each read toward its *AFP*-high end; dashed line, equal fold change.

**Supplementary Table 1 | Known structures and the rules used to judge whether a method had an output on them**. The reference directions are those fixed before the runs. For the lymphocyte aggregate of D18T2 in Fig. 6g, the direction was compared with the gradient of the signed distance to the boundary of the aggregate (Methods).

| Code | Dataset and sections | Structure | Spots of the structure | Marker genes | Reference direction |
| --- | --- | --- | --- | --- | --- |
| H1 | Head and neck, 24 sections | Nest-stroma border | Zone 1 spots and non-epithelial spots within 150 µm of a zone 1-3 spot | Epithelial and fibroblast metaprograms of the original study (50 genes each) | Local gradient of the signed distance to the epithelial boundary, pointing into the nest |
| H2 | Head and neck, 24 sections | Squamous differentiation | Zone 1-3 spots | SPRR1B, SPRR2A, SPRR3, IVL, KRT13, CNFN | As for H1 |
| H3 | Head and neck, 24 sections | Lymphoid aggregates | Non-epithelial spots in the top 5% of the mean log1p(CP10k) expression of the four marker genes among the non-epithelial spots of the section | CCL19, CCL21, MS4A1, CD79A | Toward the centroid of the structure |
| G1 | Gastric, 33 primary sections | Smooth muscle and stroma | SMSR spots | ACTA2, MYH11, DES | None |
| G2 | Gastric, 33 primary sections | Lymphocyte aggregated region | LAR spots | MS4A1, CD79A, CCL19 | Toward the centroid of the structure |
| G3 | Gastric, 33 primary sections | Cancer-stroma border | NCR or ICR spots within 150 µm of an SMSR or LAR spot, and SMSR or LAR spots within 150 µm of an NCR or ICR spot | EPCAM, KRT8, KRT18, KRT19, CDH1, COL1A1, COL1A2, COL3A1 | Local gradient of the indicator of NCR or ICR, pointing from the stroma into the cancer regions |
| C1 | Hepatocellular carcinoma, HCC1R | Immune-rich and immune-poor areas | Spots inside the immune-rich or the immune-poor outline of the original study; whether a report spans both outlines (at least 30 spots in each) was also recorded | None | From the centroid of the immune-poor to that of the immune-rich outline |
| C2 | Hepatocellular carcinoma, HCC1R-HCC4R (responders) | Regression bed | Whole section | MHC class II (CD74, HLA-DRA, HLA-DRB1, HLA-DPA1, CIITA), matrix (COL1A2, DCN, LUM, FAP), and hepatocyte (ALB, APOA1, TTR, ASGR1, CYP2E1) sets; which sets a gene group covered was also recorded | Local gradient of the hepatocyte score, pointing into the parenchyma |
